# Cryo-EM of proteoliposomes enables discovery of multiple ρ1-GABA_A_ receptor states

**DOI:** 10.64898/2026.12.15.774447

**Authors:** John Cowgill, Karan Deep Sharma, Chen Fan, Frederick A. Heberle, Milka Doktorova, Rebecca J Howard, Erik Lindahl

## Abstract

State-of-the-art methods to determine structures of membrane-bound receptors typically sacrifice physical properties of biomembranes, with increasingly evident influences on protein conformation. This problem is exemplified in the family of ɣ-aminobutyric acid type-A receptors (GABA_A_Rs), which include critical targets of widely used therapeutics, but adopt a range of conformations depending on the choice of membrane mimetic. Notably, of more than seventy published GABA_A_R structures, nearly all adopt resting-like or desensitized states; the functionally critical open state remains poorly characterized, even for subtypes like ρ1 that exhibit limited desensitization. Here, we reconstituted a human ρ1 GABA_A_R into proteoliposomes under a range of conditions, enabling discovery of multiple conformations by cryogenic electron microscopy. In the presence of agonist, one class contained an expanded pore, capable of continuous hydration and compatible with an open channel. In another, evidently desensitized class, we used deep-learning segmentation to sort particles on the basis of liposome size, yielding reconstructions with distinct side-chain arrangements. These rearrangements were recapitulated in structures of ρ1 and α5β3 GABA_A_Rs with the subtype-selective drug loreclezole, and facilitated identification of additional modulatory compounds. Liposome reconstitution further enabled structure determination in the presence of Zn^2+^, revealing a binding site and inhibitory mechanism distinct from other GABA_A_Rs. The resting-like, open and desensitized structures determined in this work thus map endpoints in the ρ1 gating landscape, and show that membrane geometry and small-molecule drugs act on shared conformational switches. This work further establishes membrane-sorted cryo-EM as a general route to access states and mechanisms that may be suppressed by alternative membrane mimetics.

## INTRODUCTION

The resolution revolution in cryogenic electron microscopy (cryo-EM) has greatly facilitated structure determination of integral multimeric human membrane proteins, but almost always after they have been extracted into detergent micelles or lipid nanodiscs^1^. This process disrupts or removes native bilayer properties such as curvature, lateral tension and specific lipid composition, which may fundamentally perturb the often delicate equilibrium between a membrane protein’s functional states. A key example is the family of ɣ-aminobutyric acid type-A receptors (GABA_A_Rs), the principal mediators of inhibitory neurotransmission in the animal brain^2–6^. Analogous to other pentameric ligand-gated ion channels (pLGICs), binding of the soluble neurotransmitter GABA to a GABA_A_R’s extracellular domain (ECD) induces a series of conformational changes, including lockdown of loop C over the agonist, counter-clockwise rotation of the ECD, and opening of a pore formed by the M2 helices of the transmembrane domain (TMD)^6^. This conformational wave enables permeation of anions that typically oppose depolarization and electrical excitability. Prolonged agonist exposure desensitizes the receptor, producing a state that is still bound to GABA but contains a nonconducting pore^6,7^. Widely used drugs including anticonvulsants, anxiolytics, and general anesthetics target specific subtypes derived from combinations of 19 GABA_A_R subunits in humans (α1-6, β1-3, γ1-3, ρ1-3, δ, ε, π and θ), making them important targets for structure determination and pharmaceutical design^3,6,8–17^.

Although the protein data bank (PDB) now contains >70 partial or full-length cryo-EM structures of human GABA_A_Rs, the full landscape of their functionally relevant conformations remains unclear. Most structures correspond to resting-like or desensitized states, while the functionally and pharmacologically crucial open states(s) remain elusive. This challenge is attributable in part to the intrinsically transient nature of GABA_A_R opening, but may be exacerbated by disruption of lipid-facing domains by incorporation into membrane mimetics, which have been increasingly shown to influence pLGIC conformational states^12,18,19^. We recently reported structures of the human ρ1 GABA_A_R, which plays key roles in neurodevelopment, retinal signaling, and hematopoietic stem cell differentiation^16,20–22^. This subtype is distinctively inhibited by exogenous and endogenous agents including anticonvulsants, neurosteroids, and zinc. The ρ1 subtype is also characterized by slow activation and limited desensitization, making it a promising system to study channel opening^21,23–28^; however, cryo-EM data in the presence of GABA have thus far yielded only an apparently desensitized state^16,29^.

To address these gaps, here we report cryo-EM structures of a human ρ1 GABA_A_R under various conditions in liposomes. In the presence of GABA, the receptor adopts distinct states in inward versus outward orientations. Specifically, receptors with the ECD facing inward adopt a previously unreported state with an expanded pore, capable of continuous hydration and compatible with an open channel. Conversely, receptors with the ECD facing outward adopt a better resolved, more constricted state comparable to previously reported desensitized structures. Taking advantage of recent rapid-segmentation algorithms, sorting of these desensitized particles on the basis of liposome size yields reconstructions with distinct side-chain arrangements, implying modulation of the receptor conformation by geometric properties of the membrane. Interestingly, these rearrangements were differentially recapitulated in structures of multiple GABA_A_Rs with the subtype-selective modulator loreclezole, and facilitated identification of additional modulatory compounds. Liposome reconstitution further enabled structure determination in the presence of Zn^2+^, revealing a binding site and inhibitory mechanism distinct from other GABA_A_Rs. This work thus offers testable models of endpoints in the GABA_A_R conformational landscape, with prospective insights into pore opening, membrane sensing, and Zn^2+^ inhibition, and demonstrates an experimental-analytical approach with potentially wide applications to characterize membrane-dependent conformational dynamics.

## RESULTS

### Cryo-EM structures of a human ρ1 GABA_A_R in liposomes

In order to alleviate potential conformational bias arising from micellar or lipid-nanodisc membrane mimetics, we first screened experimental strategies to reconstitute our previously optimized human ρ1-GABA_A_R construct (ρ1EM) from detergent into liposomes^16,30–34^. Under the conditions tested, only a week-long dialysis-based approach allowed incorporation of sufficient protein for single-particle cryo-EM (Figure S1A). Consistent with previous pLGIC studies^19^, liposomes contained a 2:1:1 molar ratio of 1-palmitoyl-2-oleoyl-phosphatidylcholine (POPC) : 1-palmitoyl-2-oleoyl-phosphatidylethanolamine (POPE) : 1-palmitoyl-2-oleoyl-phosphatidylglycerol (POPG), as well as a presumed saturating concentration (50 μM) of GABA^16,21^. Grids prepared from bath-sonicated proteoliposomes contained a range of liposome sizes, from roughly 10 nm to over 100 nm in diameter (Figure 1A).

**Figure 1:**
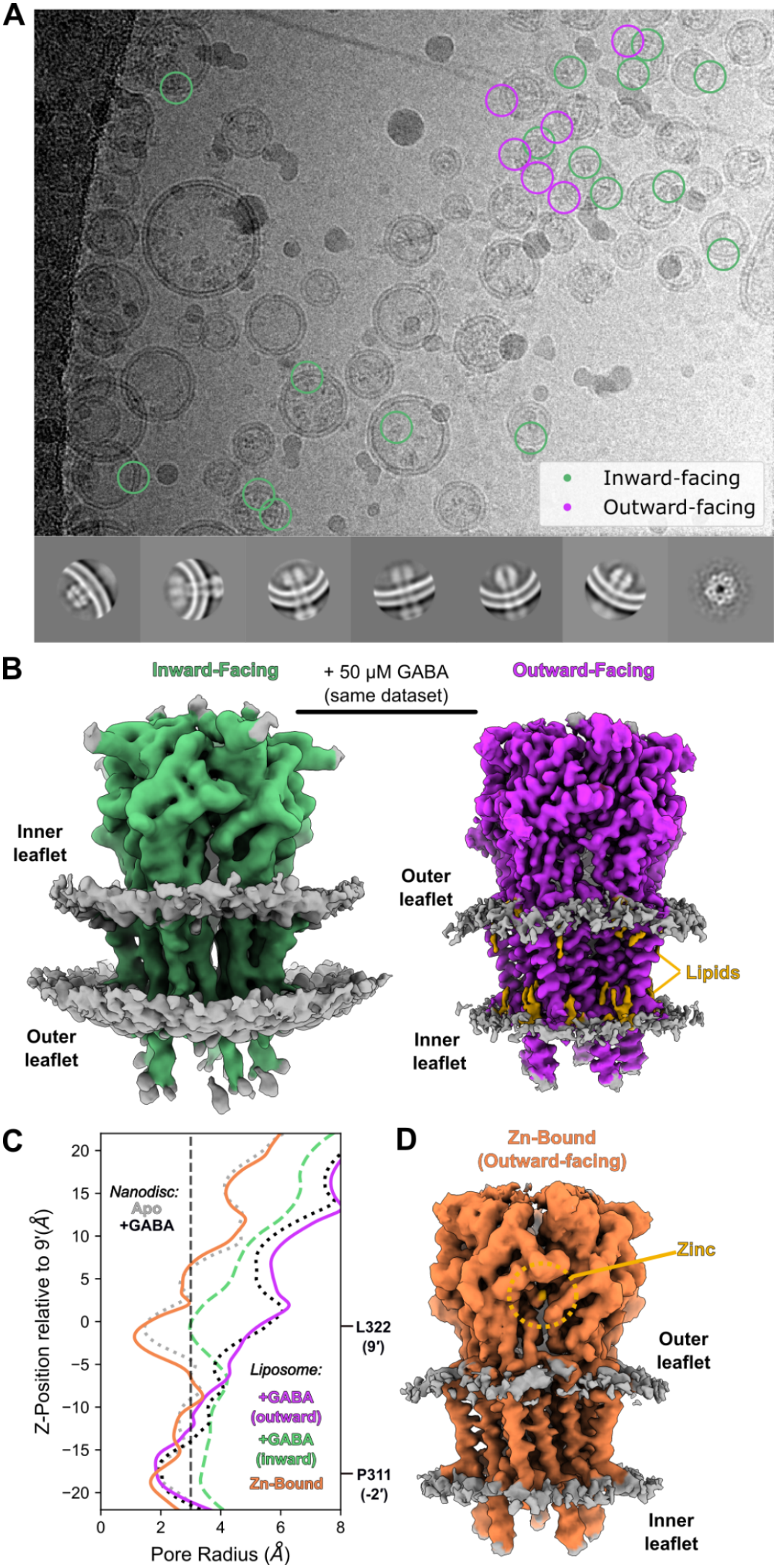
Structures of ρ1EM GABA_A_R in liposomes. A) Example micrograph of ρ1EM in liposomes. Particles used in 3D refinement are circled in green for inward-facing particles and magenta for outward-facing. Bottom insets show representative 2D classes of ρ1EM in liposomes showing distinct orientations and variable membrane geometry around the protein. B) Unsharpened density maps for ρ1EM in liposomes with 50 μM GABA in inward-facing (left, green) and outward-facing (right, magenta) orientations. Non-protein densities include modeled lipid fragments (yellow) and unmodeled regions (gray). C) Pore-radius profiles for relevant ρ1EM structures, plotted versus displacement along the transmembrane axis relative to the 9’ position. Solid profiles represent experimental structures built in maps from outward-facing liposomal particles obtained with GABA alone (magenta) or in combination with ZnCl_2_ (orange). Although side chains were not resolved in the map from inward-facing GABA-bound particles, the dashed profile (green) represents the mean of four density-guided simulations fitted to this map; for individual replicates, see Figure 2B. For reference, dotted profiles represent experimental structures previously reported in lipid nanodiscs^16^ in the presence (black, PDB ID 8OP9, desensitized) and absence (gray, PDB ID 8OQ6, resting) of GABA. Dashed vertical line indicates the predicted radius of a hydrated Cl^-^ ion. D) Unsharpened density map for ρ1EM (orange) bound to Zn^2+^ (yellow).

Our reconstitution strategy did not prefer one receptor orientation over another with respect to the liposome membrane. Accordingly, two classes of particles could be initially reconstructed, with the ECD facing the interior (inward) or exterior (outward) of the liposome as evidenced by the visible curvature of the surrounding resolved lipids (Figure 1A,B, Figure S1B). The inward-facing class accounted for a similar proportion of resolved particles as the outward-facing class (36,929 vs 32,397), although the inward-facing density was more poorly resolved (5.0 Å vs 3.1 Å overall, Figure S1, Figure S2A,B, Table 1), with no evident improvement upon further classification. Indeed, limited resolution precluded unambiguous modeling of side chains and ligands in the inward model (Figure S2). Lockdown of loop C over the orthosteric site, and rotation of the ECD with respect to the TMD, supported assignment of the inward density to a GABA-bound state (Figure S2C-E). However, densities for the pore-lining M2 helices in this class deviated from previous structures in either resting-like or desensitized states (Figure S2F). Instead, the inward density featured an expanded pore particularly at −2’, where primes (’) denote amino-acid positions relative to a conserved basic residue on M2 (Figures 1C, S2G). Modeling and prospective functional annotation of the inward state using molecular dynamics (MD) simulations are detailed in the next subsection.

**Table 1:** Cryo-EM data collection, refinement and validation statistics for ρ1EM in liposomes.

|  | **Inward-Facing<br>GABA-Bound**<br>(31KD) | **Outward-Facing<br>GABA-Bound<br>W349 Up**<br>(31KB) | **Outward-Facing<br>GABA-bound<br>W349 Down**<br>(31KC) | **Outward-Facing<br>Zinc-bound**<br>(31KE) |
|---|---|---|---|---|
| **Data collection and processing** |  |  |  |  |
| Magnification | 105,000 | 105,000 | 105,000 | 130,000 |
| Voltage (kV) | 300 | 300 | 300 | 300 |
| Electron exposure (e<sup>–</sup>/Å<sup>2</sup>) | 50 | 50 | 50 | 50 |
| Defocus range (μm) | 1.0-2.8 | 1.0-2.8 | 1.0-2.8 | 1.0-2.8 |
| Pixel size (Å) | 0.828 | 0.828 | 0.828 | 0.65 |
| Symmetry imposed | C5 | C5 | C5 | C5 |
| Initial particle images | 315,261 | 315,261 | 315,261 | 118,354 |
| Final particle images | 18,845 | 24,168 | 4,999 | 20,111 |
| Map resolution (Å) | 5.10 | 3.10 | 3.49 | 3.97 |
| FSC threshold | 0.143 | 0.143 | 0.143 | 0.143 |
| **Refinement** |  |  |  |  |
| Initial Model used | 8OP9 | 8OP9 | 8OP9 | 8OP9 |
| Model resolution (Å) | 6.40 | 3.09 | 3.54 | 4.06 |
| FSC threshold | 0.5 | 0.5 | 0.5 | 0.5 |
| Map sharpening *B* factor (Å<sup>2</sup>) | -247.48 | -64.11 | -50.05 | -101.44 |
| Model composition |  |  |  |  |
| Non-hydrogen atoms | 7105 | 14070 | 14070 | 13650 |
| Protein residues | 1660 | 1660 | 1660 | 1660 |
| Ligands | 10 | 50 | 50 | 15 |
| *B* factors (Å<sup>2</sup>) |  |  |  |  |
| Protein | 301.97 | 84.25 | 88.45 | 100.45 |
| Ligand | 267.73 | 117.40 | 120.71 | 118.03 |
| R.m.s. deviations |  |  |  |  |
| Bond lengths (Å) | 0.002 | 0.018 | 0.018 | 0.003 |
| Bond angles (°) | 0.648 | 1.430 | 1.453 | 0.675 |
| Validation |  |  |  |  |
| MolProbity score | 1.03 | 1.32 | 1.54 | 1.54 |
| Clashscore | 1.07 | 4.65 | 6.81 | 8.03 |
| Poor rotamers (%) | 0.00 | 0.00 | 0.00 | 0.00 |
| Ramachandran plot |  |  |  |  |
| Favored (%) | 96.59 | 97.62 | 97.07 | 97.50 |
| Allowed (%) | 3.35 | 2.38 | 2.93 | 2.50 |
| Disallowed (%) | 0.06 | 0 | 0 | 0 |

Processing of the outward-facing particles enabled confident model building, including nonprotein densities attributable to GABA in the five orthosteric ECD-ligand sites, and lipids surrounding the TMD (Figure 1 and Figure S2). The M2 helices adopted a funnel-shaped pathway with particular constriction at −2’, corresponding to previous structures in lipid nanodiscs assigned to the desensitized state^16^. Interestingly, focused classification allowed subdivision and refinement of two distinct outward-facing densities, both evidently desensitized, but differing in the orientation of a Trp side chain (W349) at the TMD-subunit interface (Figure S1G–H, S2A-C, Table 1). Further investigation of side-chain heterogeneity as a function of liposome size is detailed in the fourth subsection below.

Finally, we asked whether reconstitution in liposomes might offer an alternative context to probe other environmental factors. Zinc ions are known to modulate various GABA_A_Rs, with physiological relevance particularly in the context of cerebral ischemia^35,36^. Whereas previous structures of β3-containing GABA_A_Rs have shown Zn^2+^ coordination by subtype-specific His residues in the outer transmembrane pore^15,37^, an unrelated mechanism is thought to underlie Zn^2+^ inhibition of ρ1^25,26^. However, previous efforts to resolve Zn^2+^ with ρ1EM have been hindered by rapid aggregation of nanodisc-reconstituted receptors in the presence of ZnCl_2_. Proteoliposomes containing ρ1EM appeared to tolerate ZnCl_2_ more effectively, enabling reconstruction of a single class of outward-facing particles; inward-facing particles were visually evident, but failed to constitute a resolvable class. The M2 helices in the Zn^2+^-ρ1EM structure adopted a barrel-like profile (Fig 1C), comparable to previous structures in lipid nanodiscs assigned to the apo-resting state^16^. Furthermore, nonprotein density attributable to Zn^2+^ was visible directly in a pocket below the orthosteric site (Figure 1D), coordinated by charged and polar residues as detailed in the fourth subsection below. Although we also included 50 μM GABA in this preparation, no density could be built as GABA.

### An open state of inward-facing ρ1EM

To systematically fit an atomic structure to the moderately resolved inward-facing ρ1EM map, and gain insight into the prospective hydration of the ion-conduction pathway, we next used density-guided MD simulations^38,39^. Starting from a model built in the outward-facing desensitized state, experimental conditions were approximated by adding explicit water, ions, and lipids in the same ratio as in our prepared liposomes (see Methods). After a short equilibration, cross-correlation to the inward-facing density was added as a potential alongside the MD force field, guiding the protein model to increasingly fit the inward-facing map. Due to uncertainties in side-chain orientation at the reconstructed resolution, we applied the guiding potential only to the protein backbone, allowing side chains to explore conformational space according to their physicochemical properties while the backbone structure was driven into the experimental density.

In the outward-facing structure used as a starting model, initial setup for MD simulations showed the ion conduction pathway to dehydrate across a ∼7-Å linear span surrounding the −2’ gate (Figure 2A). This profile was consistent with previous simulations of GABA-bound structures in nanodiscs, and with annotation as a non-conducting desensitized state^16^. Across four replicate density-guided simulations, increasing cross-correlation to the inward-facing map was accompanied by conversion of the pore from a funnel- to barrel-like shape, expanding the radius between the five P311 (−2’) residues while partly constricting the L322 (9’) residues (Figure 2B,C, Figure S3A,C). Notably, expansion at −2′ enabled hydration of a continuous permeation pathway; the pore radius was consistently above 3 Å, the expected limit based on previous studies of conductance in ρ1^40^ (Figure 2A,B, Figure S3A,B). Accordingly, this structure is hereafter referred to as an open state.

**Figure 2:**
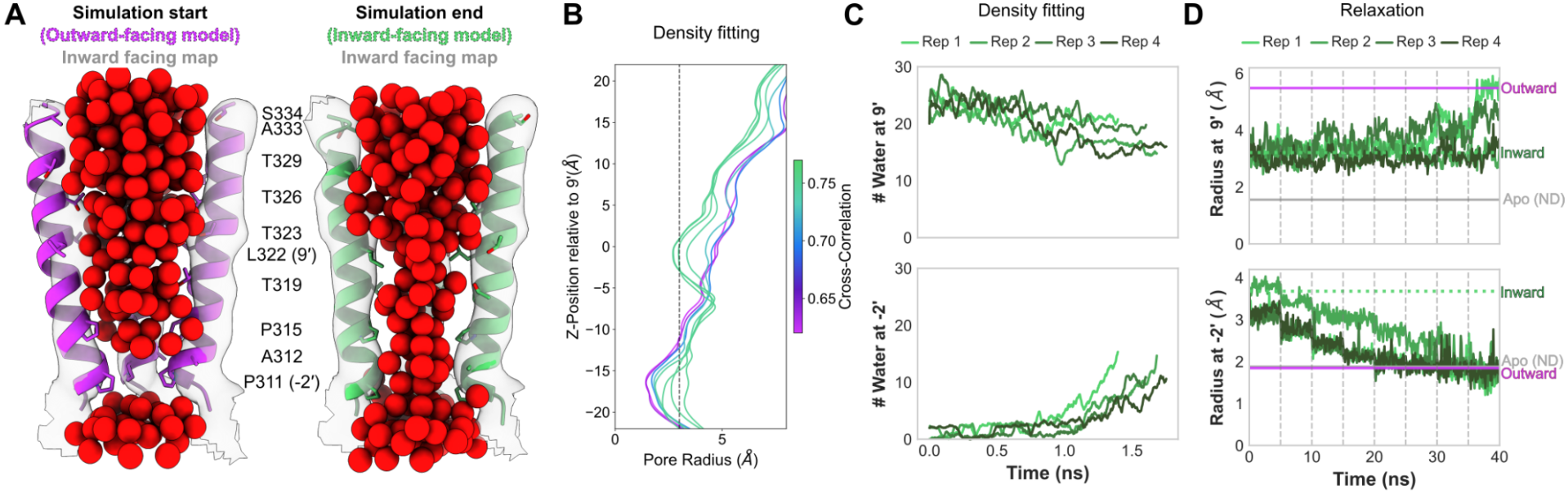
An open state of inward-facing ρ1EM. A) Side view of the initial simulation system built and equilibrated from the outward-facing desensitized state model (left) and final snapshot of one replicate of density fitting simulations. Both models are overlaid with the inward-facing density map shown in a transparent surface and pore-lining residues shown in sticks. Red spheres represent the positions of waters. B) CHAP pore profiles during one replicate of density colored by the cross-correlation to the density map. The dashed line represents a radius of 3 Å that is expected for the open state based on ion selectivity measurements. C) Pore hydration at L322 (9′, top) and P311 (−2′, bottom) over the course of four replicates of density fitting simulations. D) Pore radii at 9′ (top) and −2′ (bottom) as a function of simulation time during relaxation of backbone restraints from the final density-fit models. Vertical dashed lines mark boundaries between changes in restraints as follows: 1000 kJ/mol (0-5 ns), 800 kJ/mol (5-10 ns), 600 kJ/mol (10-15 ns), 400 kJ/mol (15-20 ns), 200 kJ/mol (20-25 ns), 100 kJ/mol (25-30 ns), 50 kJ/mol (30-35 ns), and 0 kJ/mol (35-40 ns). Horizontal dashed lines mark radii observed in reference structures as labeled.

Given that the open state was not previously observed in detergent micelles or lipid nanodiscs, nor arose spontaneously by MD^16,17,29^, we next asked whether this state might be unstable once fitting to the experimental density was removed. Starting from the system output from each density-guided MD simulation, we applied a relaxation with progressively decreasing positional restraints on the backbone, terminating in a brief (5-ns) phase with no restraints. As positional restraints were removed, we indeed observed contraction at the −2’ gate, eventually restoring a radius comparable to resting-like or desensitized structures (Figure 2D). The 9’ gate remained wide during relaxation, expanding in some replicates to approximate the outward-facing desensitized structure.

We further asked whether preparation of the system from the outward-facing desensitized structure might bias the simulation to recover that state, for example due to differential lipid packing around the initial configuration. Starting from a manually refined model of the open structure (Table 1), with side chain arrangements approximated in ISOLDE^41^, we generated four new replicate simulation systems with randomized arrangements of lipids, water, and ions. During 500-ns unrestrained MD simulations, contraction was again observed at the −2’ gate to ≤3 Å (Figure S3D). At the 9’ gate, two replicates produced expansion to a desensitized-like radius, while two produced contraction towards the resting-like state. In contrast, unrestrained simulations of the outward-facing structure retained a desensitized profile of the pore (Figure S3E). Thus, the pore of the inward-facing open state appears to distinctively convert to either a resting- or desensitized-like state under standard MD conditions in these relatively simple planar lipid bilayer models.

### Membrane-facing geometry varies with conformational state

Although few structures of GABA_A_Rs have been annotated as open, those that have been published exhibited notable similarities to the open ρ1EM structure from inward-facing liposomal particles (Figure S4A). Open ρ1EM differed by only 1.7 Å backbone root-mean-squared deviation (RMSD) versus a human α5β3 GABA_A_R determined in detergent micelles^4^, or by 2.9 Å versus a human π GABA_A_R in styrene maleic acid (SMA) nanodiscs^42^. Similarities were also evident to structures of α1 glycine receptors (GlyRs) in both E3D1 membrane-scaffold protein^43^ and SMA nanodiscs^44^.

Conformational differences between open and desensitized liposome structures of ρ1EM could be readily observed by superposing their TMDs (Figure 3A-C), visualizing a morph between the two states (Video), or monitoring the fitting transition across density-guided MD simulations (Figure 3D). To streamline description of structural features involving receptors in multiple orientations, we refer here to the ECD-proximal and -distal transmembrane regions as the “upper” and “lower TMD,” respectively. In several respects, the upper and lower TMD exhibited distinct structural rearrangements in open and desensitized states.

**Figure 3:**
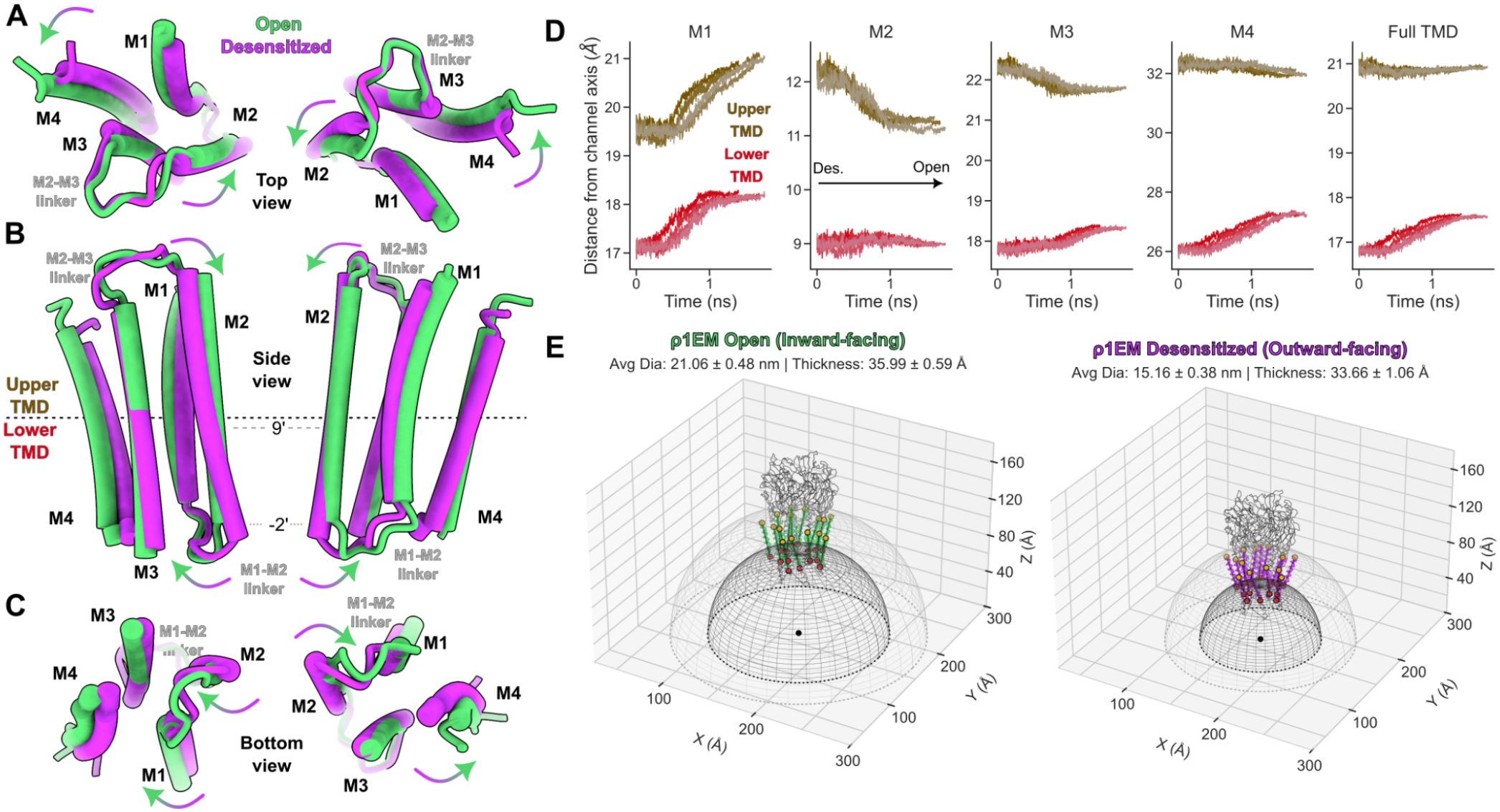
Reduced TMD taper in the open versus desensitized state. A) Top view of ρ1EM in open (green) and closed (magenta) structures aligned by their TMDs. Only two subunits are shown for clarity and the arrows are added showing the direction of displacement of specific elements. B) Side view of open and desensitized TMD shown as in panel A. The dotted line marks the separation between the upper and lower TMD used for analysis in panel D. C) Bottom view of open and desensitized TMD shown as in panel A. D) Movements of the center of mass of the upper (yellow) and lower (red) parts of each helix and the full TMD from density fitting simulations. The four replicates are overlaid and distinguished by shade. E) Fitting of the taper of the membrane-facing helices in the TMD for the open (left) and desensitized (right) models. A trace of the protein backbone is added in gray for reference. Helical regions included in the fit are highlighted in green and magenta for the open and desensitized states, respectively. The upper hemispheres of the inner (red) and outer (yellow) spheres are shown as mesh surfaces.

In the upper TMD of each subunit, the M1 helix was displaced ∼1.5 Å outward from the pore axis in open versus desensitized structures (Figure 3A,B,D, Video X). Conversely, the M2 and M3 helices were relatively contracted toward the open pore (Figure 2B, Figure 3A,B,D, Video X). For the M4 helix, and each subunit overall, the dominant difference in open versus desensitized states was a counter-clockwise rotation when viewed from above (Figure 3A, Video X), with little change in radial distance with respect to the channel pore (Figure 3B,D). In the lower TMD, the open versus desensitized structure exhibited displacement of the M1, M3, and M4 helices outward from the pore axis to varying degrees. Interestingly, net displacement of the pore-lining M2 helices was negligible, due to coordinated expansion at −2’ and contraction at 9’; still, the lower TMD of the open structure was expanded by ∼1 Å overall.

To varying degrees in both open and desensitized structures, the center of mass (COM) of each subunit’s upper TMD was positioned further from the channel pore than that of its lower TMD (Figure 3D). The membrane-facing surface of each subunit was thus effectively tilted with respect to the channel axis, resulting in an intrinsic taper of the membrane-protein interface. To quantify this taper, we fit atomic models of the membrane-facing helices (M1, M3, and M4) into concentric spheres representing the upper and lower leaflet boundaries of an idealized membrane (Figure 3E). A steeper tilt of the TMD surface with respect to the surrounding membrane would produce a steeper local taper and smaller average idealized diameter of the associated local leaflet spheres. Using this approach, the open-structure fit indicated a shallower taper (larger sphere diameter) compared to the desensitized structure (21 vs 15 nm), consistent with a relatively expanded lower TMD. This difference in diameter evolved steadily within 1.5 ns of density-fitting MD simulations to the open map (Figure S4D). Similar trends were obtained using alternative tools to measure the structure-matching diameter, including PPM3.0^45^ or MemPrO^46^ (Figure S4B).

For comparison, resting-like structures of ρ1EM determined in the presence of Zn^2+^, or from a previous apo condition in nanodiscs^16^, have a modest taper associated with an idealized-sphere diameter intermediate between those of open and desensitized structures (Figure S4C). We also estimated the idealized membrane thickness around ρ1EM based on the distance between the idealized leaflet spheres, but did not observe a substantial difference in open versus desensitized structures (Figure 4E). Thus, although all idealized diameters associated with ρ1EM predicted outward-facing orientations within the range of our experimental liposomes, the open states appeared to be less biased towards outwardly curved membranes than either of the previously observed states. Interestingly, several pLGICs exhibit state dependence of associated sphere diameters, though to varying extents and with variable patterns among resting-like, open, and desensitized structures (Table 2). More dramatic effects on ideal diameters are evident for mechanosensitive channels such as PIEZO1^47^ (Figure S4E).

**Figure 4:**
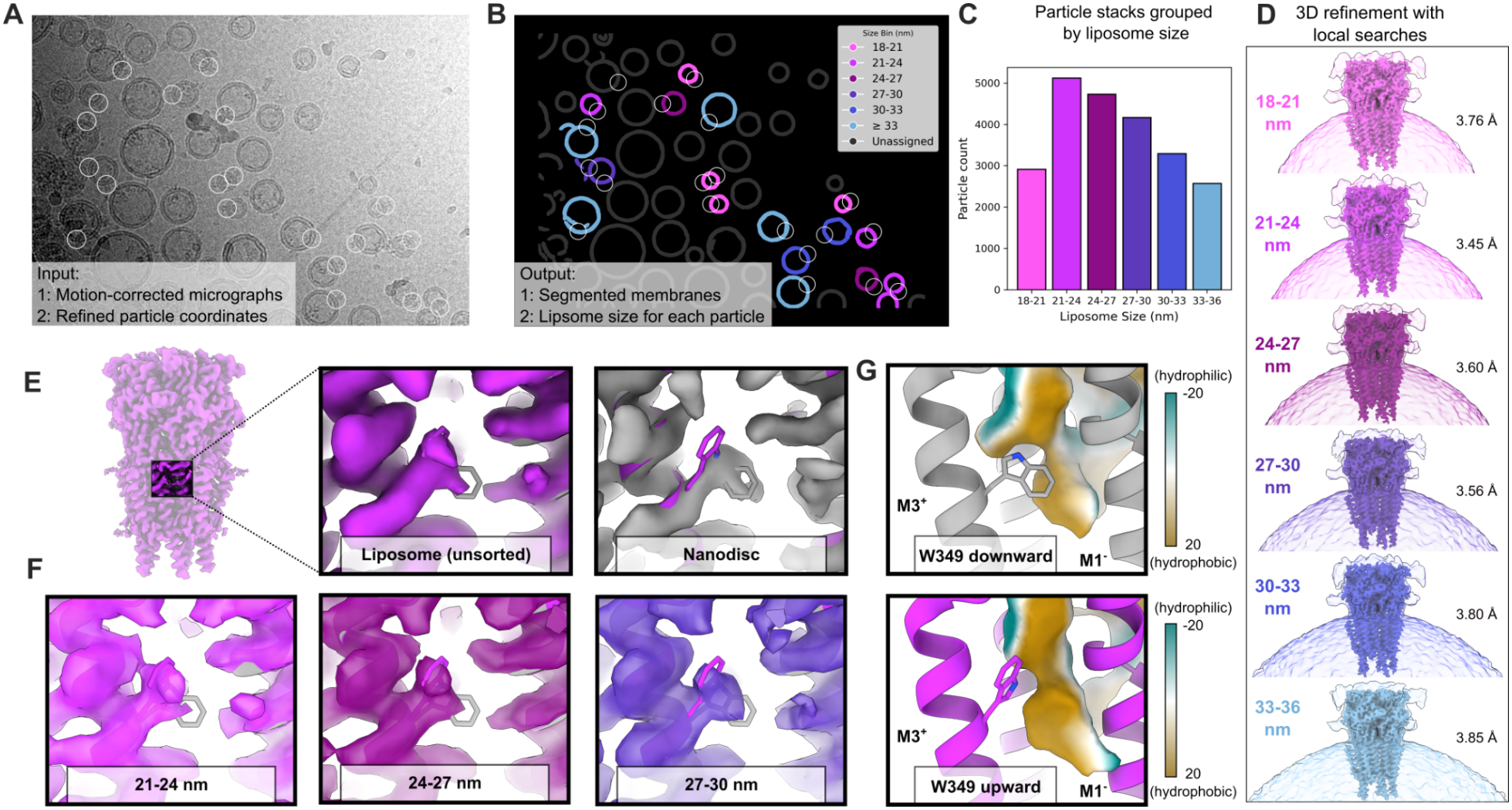
Geometry-sensitive opening of cavity at TMD subunit interface. A) Example motion-corrected micrograph showing particle coordinates from RELION refinement circled in white. B) Segmented membranes from MembraneFinder with particle-containing liposomes colored by liposome diameter according to inset color legend. C) Histogram of particle count as a function of liposome diameter in 3 nm bin sizes colored in the same scheme as panel B. D) Unsharpened maps (opaque) overlaid with gaussian blurred maps (transparent) from 3D refinement for particles from liposomes of 18 to 36 nm in 3 nm windows according to the labels on the left. The resolution of each map is provided on the right side. E) Left: Unsharpened map of the unsorted particle stack of the outward-facing receptor highlighting the subunit interface. The expanded view the W349 upward (magenta) and downward (gray) models are shown overlaid with the density in the unsorted outward-facing map (middle) or nanodisc structure (right). F) Equivalent view of the W349 upward (magenta) and downward (gray) models are shown overlaid with the density maps from the 21-24 nm (left), 24-27 nm (middle), and 27-30 nm (right) particle sets. G) Cavities colored by protein hydrophobicity for the W349 downward (top, gray) and W349 upward (bottom, magenta) models.

**Table 2:** Diameter and thickness analysis of various pLGICS with resting-like, open, and desensitized conformations resolved.

| **Receptor** | **State** | **PDB** | **Diameter** | **Thickness** |
|---|---|---|---|---|
| ρ1 GABA<sub>A</sub>R | Resting-like | 8OQ6 | 19.52 ± 0.38 nm | 34.27 ± 1.16 Å |
|  | Open | 31KD | 21.06 ± 0.48 nm | 35.99 ± 0.59 Å |
|  | Desensitized | 31KB | 15.16 ± 0.38 nm | 33.66 ± 1.06 Å |
| α1 GlyR<br>(Nanodisc) | Resting-like | 6UBS | 46.09 ± 0.67 nm | 31.77 ± 4.17 Å |
|  | Open | 6UD3 | 43.49 ± 0.63 nm | 31.19 ± 4.28 Å |
|  | Desensitized | 6UBT | 45.55 ± 0.63 nm | 31.12 ± 4.29 Å |
| α1 GlyR<br>(SMA) | Resting-like | 6PM3 | 36.74 ± 0.63 nm | 32.20 ± 3.95 A |
|  | Open | 6PM2 | 38.52 ± 0.62 nm | 32.32 ± 3.55 A |
|  | Desensitized | 6PM1 | 35.64 ± 0.62 nm | 32.13 ± 3.78 A |
| ELIC | Resting-like | 9NGF | 14.03 ± 0.46 nm | 33.15 ± 2.51 Å |
|  | Open | 9NGC | 14.22 ± 0.44 nm | 32.64 ± 2.34 Å |
|  | Desensitized | 9NGQ | 13.82 ± 0.43 nm | 33.04 ± 2.21 Å |
| α7 nAchR | Resting-like | 7KOO | 21.12 ± 0.46 nm | 37.20 ± 3.00 Å |
|  | Open | 7KOX | 22.99 ± 0.73 nm | 35.43 ± 2.77 Å |
|  | Desensitized | 7KOQ | 19.47 ± 0.48 nm | 37.16 ± 2.94 Å |

### Geometry-sensitive opening of a cavity at TMD subunit interfaces

Given that structures in different apparent functional states were associated with different idealized spheres, we next asked whether we could detect structural differences in ρ1EM as a function of liposome size. Since our liposomes are largely spherical, sorting particles by liposome diameter should also separate them based on local membrane geometry (Figure 4A), as has been recently shown among liposome structures of BK^48,49^ and Piezo^50^ channels. To this end, we developed a custom U-net++ segmentation algorithm to rapidly identify and mask liposomal membranes (Figure 4B, see Methods). Fitting these masks to circles, and correlating them with particle coordinates extracted from RELION star files, enabled us to attribute a liposome size to each particle previously assigned to the outward-facing class. We then binned these particles by liposome diameter, covering a range of 18–36 nm in 3-nm windows (Figure 4C). The six resulting particle classes contained ≥3,000 particles each, sufficient to resolve maps to ≤3.85 Å (Figure 4D). Membrane densities visible at low contour exhibited visibly greater local curvature in classes derived from smaller liposomes.

Consistent with the unsorted outward-facing liposomal class, subclasses from smaller and larger liposomes exhibited apparent desensitized configurations of the pore-lining helices (Figure S5A). However, they differed in local side-chain arrangements, particularly for M3 residue W349 (Figure 4E, Figure S5B). This side chain is located in the upper TMD, at the membrane-facing entrance to an intersubunit cavity that has been implicated in allosteric modulation of multiple GABA_A_R subtypes^11,12,15^ (see next subsection). In previous lipid-nanodisc structures of ρ1EM, W349 orients down towards M1 of the neighboring subunit, partly occluding the intersubunit cavity^16,29^. In the unsorted outward-facing class, density for W349 was indeterminate, suggesting the presence of partially occupied rotamers. Indeed, reconstructions from liposomes under 24 nm featured clear density for W349 in an alternative orientation, facing up toward the M2–M3 loop of the same subunit (Figure 4F, Figure S5B). A reconstruction from liposomes 24–27 nm in diameter contained a bifurcated density attributable to a mix of rotamers, while the 27–30 nm range favored the downward orientation previously observed in nanodiscs. For larger liposomes, lower overall resolution made assignment of W349 rotamers indeterminate. To probe the robustness of this apparent conformational dependence on liposome size, we also ran liposome sorting with the 3-nm bin boundaries shifted by 0.5 nm, thus redistributing ∼20% of particles in each window (Figure S5C). The resulting density maps showed similar trends as in the initial binning, with W349 favoring an upward orientation in <23.5-nm liposomes, and a downward orientation in 26.5–29.5 nm liposomes. Further, similar results were produced using a different U-net architecture for segmentation, indicating that this approach is robust across multiple segmentation algorithms (Figure S5D-E).

As introduced in the first subsection, we used focused classification on the W349 region to subdivide the original outward-facing class into better-resolved densities with different configurations around this pocket (Figure S1F–H). In 18/20 replicate classification rounds, the resulting maps could be distinguished on the basis of W349 orientation (Figure S5F). For these productive classification runs, we then calculated the distribution of particles in the W349-up versus -down classes, finding that smaller liposome sizes tended to be enriched in the class with W349 oriented upward (Figure S5G). As an alternative monitor, mean liposome diameter was 0.4 nm greater in W349-down classes (Figure S5H). We then used a consensus stack of particles (18%), associated with the W349-down class in at least 6 of the 18 productive classification runs, to reconstruct a map in the W349-down state; remaining particles were used to reconstruct the W349-up state. Based on deposited models built from these subclassified maps, cavity analysis^51^ verified substantial accessibility of the subunit interface when W349 was oriented up, versus relative occlusion in the state with W349 down (Figure 4I). Thus, subclassification on the basis of liposome size enabled refinement of a previously unreported configuration of a key modulatory pocket. Interestingly, W349 oriented downward in the resting-like structure we determined from outward-facing particles in liposomes with Zn^2+^ (see below) (Figure S5G). Although particle counts were not sufficient to subdivide inward-facing or Zn^2+^-bound classes of ρ1EM on the basis of liposome size, it will be important in future work to further explore conformational biases associated with membrane geometry. Overall, accessibility of the W349-proximal cavity appears to vary with both membrane properties and functional state, suggesting it could be exploited to develop ρ-selective allosteric modulators.

### Alternative pocket configurations determine modulation by candidate drugs

The apparently membrane-sensitive pocket surrounding W349 has been previously implicated in subtype-selective modulation of GABA_A_Rs^15,52,53^. For instance, GABA_A_R subtypes containing α and β subunits are potentiated by various general anesthetics, sedatives, and anticonvulsants via the equivalent pocket at β-α interfaces^6,11,12,15^. Conversely, sequence divergence in this pocket appears to underlie insensitivity of ρ-type GABA_A_Rs to general anesthetics^53^. Interestingly, the triazole derivative loreclezole acts as a positive allosteric modulator of GABA_A_Rs containing α and β2/3 subunits, but as a negative allosteric modulator of ρ1^24^. Loreclezole is a prospective anticonvulsant scaffold with particular promise for subtype selectivity^54^, though the mechanistic basis for its differential effects remain unclear. We therefore asked whether loreclezole binding might reveal subtype-selective mechanisms of GABA_A_R modulation via the membrane-sensitive cavity, with potential therapeutic implications.

Preparation of ρ1EM cryo-EM grids with loreclezole, with or without GABA, yielded a single class of particles in each dataset (Figures 5A, S6 and Table 3). Consistent with previous studies^16,17,29^, we obtained these structures in lipid-saposin nanodiscs in order to optimize visualization of ligand interactions, achieving overall resolutions <2.2 Å. Structures with loreclezole in the absence and presence of GABA contained superimposable pore profiles with a constricted 9’ gate, indicating the drug prevents activating transitions (Figure S7A–C). Indeed, GABA binding in the presence of loreclezole was associated with only a ∼2° counter-clockwise rotation of the ECD relative to the TMD, compared to >6° rotation with GABA alone (Figure S7D–F). Structures with loreclezole were therefore annotated as resting-like or partially-locked in the absence or presence of GABA, respectively.

**Figure 5:**
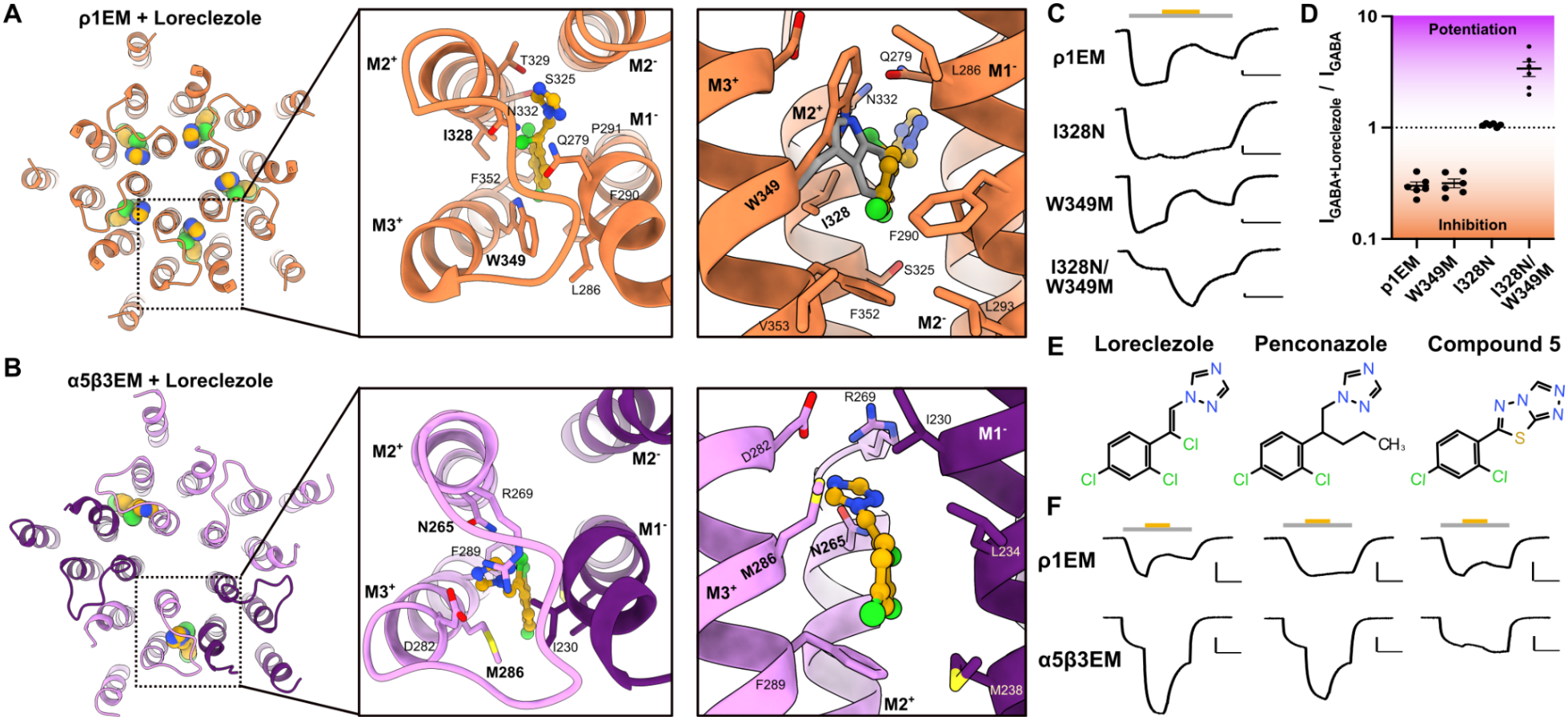
**Alternative pocket configurations determine modulation by candidate drugs.**A) Loreclezole binding sites in ρ1EM shown as a top view of the TMD (left) with a zoomed view of a single binding site shown from the top (middle) and side (right). Gray sticks show the position of W349 in nanodisc structures determined in the absence of loreclezole. B) Loreclezole binding sites in α5β3EM shown as a top view of the TMD (left) with a zoomed view of loreclezole bound at site 2 shown from the top (middle) and side (right). C) Example traces of ρ1EM and mutants in response to coapplication of loreclezole (yellow bar) during a pulse of GABA at EC20 (gray bar). Scale bars represent 120 s (horizontal) and 100 nA (vertical). D) The modulation of GABA-activated currents by loreclezole for ρ1EM and mutants. Lines mark the average modulation from 6 oocytes shown as individual points with error bars marking ± SEM. E) Chemical structures for loreclezole, penconazole, and compound 5. F) Example traces of ρ1EM and α5β3EM treated with loreclezole (left), penconazole (middle) or compound 5 (right) during an application of GABA at EC20. Scale bars represent 100 s on the horizontal axis and 500 nA on the vertical axis.

**Figure 6:**
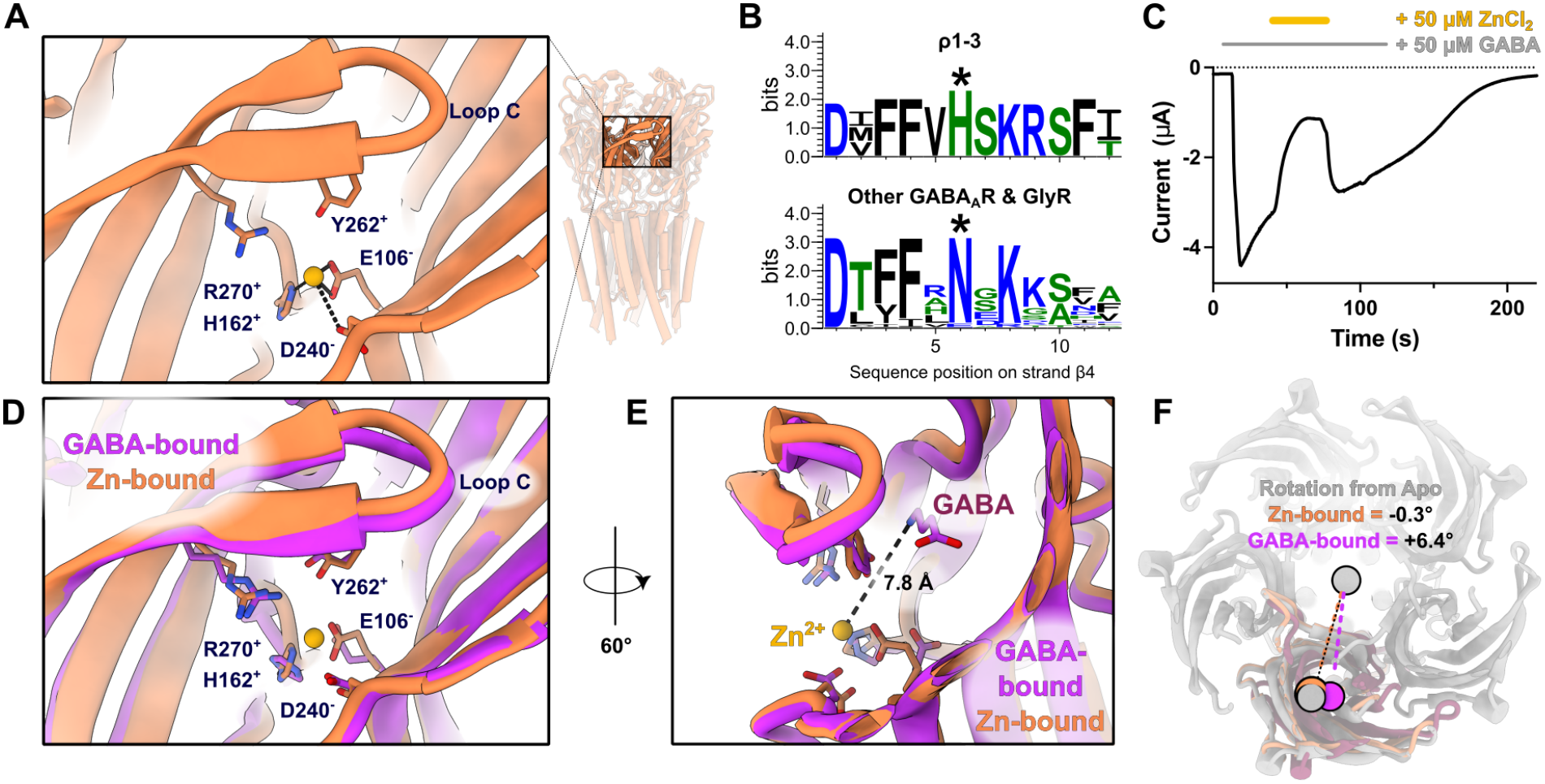
**Zinc ions reverse channel activation by GABA**A) Left: Zoomed view of the Zn^2+^ binding site in ρ1EM. Residues within 4.5 Å are shown as sticks and polar groups within 4 Å of Zn are shown as dashed lines. Right: Full view of Zn-bound channel showing the position of the zoomed view. B) Sequence logo plots for human ρ1-3 (top) and all other human GABA_A_ and Glycine receptor (GlyR) subunits (bottom), highlighting the position of H162 in the ρ1 sequence with a star. Polar residues are colored green, charged residues are blue, and hydrophobic residues are black. C). Example trace from two-electrode voltage clamp from *Xenopus laevis* oocytes expressing ρ1EM showing activation by 50 μM GABA followed by a reversible inhibition by coapplication with 50 μM ZnCl_2_. D). Overlay of the GABA-bound (magenta) and Zn-bound (orange) ρ1EM structures shown at the same view as panel A. E) Rotation of the view in panel F to show the relative position of the GABA and Zn-binding sites. F) Rotation of the ECD in the Zn-bound structure (orange) and GABA-bound structure (magenta) compared to the Apo structure (gray). Spheres mark the centers of mass for single ECD subunits and dashed lines are added to connect the centers of mass to the individual subunits to the center of mass for the full ECD to highlight the rotation movement. Protein models are overlaid as transparent cartoons for reference.

**Table 3.** Cryo-EM data collection, refinement and validation statistics for for ρ1EM and α5β3EM in nanodiscs.

|  | **ρ1+Loreclezole**<br>(9G7A) | **ρ1+Loreclezole +GABA**<br>(9G7B) | **α5β3+Loreclezole +GABA+ Mb25**<br>(9RL5) |
|---|---|---|---|
| **Data collection and processing** |  |  |  |
| Magnification | 130,000 | 130,000 | 130,000 |
| Voltage (kV) | 300 | 300 | 300 |
| Electron exposure (e<sup>–</sup>/Å<sup>2</sup>) | 44 | 44 | 50 |
| Defocus range (μm) | 0.8-1.8 | 0.8-1.8 | 0.8-1.8 |
| Pixel size (Å) | 0.67 | 0.6725 | 0.65 |
| Symmetry imposed | C5 | C5 | C1 |
| Particle images | 172,460 | 194,149 | 90,532 |
| Map resolution (Å) | 2.12 | 2.18 | 3.14 |
| FSC threshold | 0.143 | 0.143 | 0.143 |
| **Refinement** |  |  |  |
| Initial Model used | 8OQ6 | 8OQ6 | 9HNS |
| Model resolution (Å) | 2.25 | 2.27 | 3.26 |
| FSC threshold | 0.5 | 0.5 | 0.5 |
| Map sharpening *B* factor (Å<sup>2</sup>) | -52.0 | -59.1 | -57.91 |
| Model composition |  |  |  |
| Non-hydrogen atoms | 14366 | 13341 | 118 |
| Protein residues | 1670 | 1610 | 1816 |
| Ligands | 51 | 56 | 40 |
| *B* factors (Å<sup>2</sup>) |  |  |  |
| Protein | 4.71 | 17.01 | 92.45 |
| Ligand | 11.55 | 38.56 | 106.27 |
| R.m.s. deviations |  |  |  |
| Bond lengths (Å) | 0.005 | 0.002 | 0.012 |
| Bond angles (°) | 0.957 | 1.884 | 1.057 |
| Validation |  |  |  |
| MolProbity score | 1.32 | 1.62 | 1.54 |
| Clashscore | 5.34 | 5.52 | 6.22 |
| Poor rotamers (%) | 0.66 | 0.00 | 0.00 |
| Ramachandran plot |  |  |  |
| Favored (%) | 97.88 | 95.35 | 96.82 |
| Allowed (%) | 2.12 | 4.34 | 3.18 |
| Disallowed (%) | 0 | 0.31 | 0 |

In contrast to previous ρ1EM structures, structures with loreclezole included a non-protein density at each intersubunit transmembrane interface, which could be modeled as the candidate drug in an unambiguous orientation (Figures 5A and S6). The dichlorophenyl ring of loreclezole occupied a shallow hydrophobic region coordinated by M2-I328 and M3-W349 on the principal face of one subunit, and by the M1 helix (L286, F290, and P291) on the complementary face of the neighboring subunit. As described in the preceding subsection, W349 has been resolved in a downward orientation in previously published ρ1EM structures, largely occluding the intersubunit cavity^16,29^. In structures with loreclezole, W349 oriented up towards the outer membrane surface, creating an access route for the drug. Thus, whereas we initially observed the W349-up configuration only in small liposomes (see previous subsection), loreclezole enabled us to capture it in lipid nanodiscs, supporting the relevance of this configuration to a generalized gating landscape for ρ1EM. The relatively polar triazole ring of loreclezole was buried deep in the transmembrane pocket, making polar contacts with principal M2-T329 and -N332 residues, and with complementary M1-Q287 and M2-S334 residues. Comparison to structures with GABA alone indicated that this cavity substantially contracts upon activation, resulting in clashes with residues including W349 (Figure S7B). We previously reported a parallel mechanism for inhibition of ρ1EM by estradiol, which binds in an adjacent intersubunit pocket under the M2–M3 loop^29^. Although loreclezole and estradiol occupy nonoverlapping binding sites, both inhibitors produce partially-locked states in the presence of GABA, and similarly block activating transitions of the upper M2 helices.

To understand the inverse effects of loreclezole on different GABA_A_R subtypes, we then mixed the drug with a GABA-bound human α5β3 GABA_A_R (α5β3EM), which we recently characterized in resting-like and activated-desensitized states in lipid-saposin nanodiscs. As expected, the resulting dataset yielded a single class of particles in the activated-desensitized state^15^ (Figures 5B, S6 and Table 3). Non-protein densities could be modeled as loreclezole in the intersubunit pockets at both β-α interfaces; densities at α-β interfaces were indistinguishable from those modeled as membrane lipids in previous α5β3EM structures^15^ (Figure S6). Although loreclezole occupied a similar site in α5β3EM and ρ1EM when viewed from the membrane plane, it was displaced outward from the channel pore when viewed from the extracellular side of α5β3EM, involving limited contacts with the principal M2–M3 and complementary M1 helices. In particular, the dichlorophenyl ring made hydrophobic contacts with M3-M286 (equivalent to W349 in ρ1EM) on the principal β3 subunit and M1-I230 on the complementary α5 subunit. The triazole ring was coordinated by principal β3-subunit residues M2-N265 (equivalent to I328 in ρ1EM), M2-R269, M3-D282, and M3-F289, with no access to the complementary α5 M2 helix. The shallow pose of loreclezole in α5β3EM appeared to allow binding in the relatively constricted activated-state pocket, in contrast to the deeper pose in ρ1EM that selected for a nonconducting pore.

Having identified distinct binding modes of loreclezole at overlapping intersubunit sites in ρ- and αβ-subtype GABA_A_Rs, we next tested the influence of specific amino-acid contacts on modulation by this drug. As described above, ρ1 residues M2-I328 and M3-W349 (equivalent to β3 residues M2-N265 and M3-M286 respectively) made differential contacts with loreclezole in ρ1EM and α5β3EM structures. In M2, substituting the equivalent β3 residue (I328N) ablated loreclezole inhibition of EC_20_ GABA-activated ρ1EM currents in oocytes (Figure 5C–D and S7G). Adding the M3 substitution (W349M) further inverted the phenotype, producing potentiation rather than inhibition by loreclezole. This profile echoed previously reported effects of etomidate and topiramate, which are largely inactive at ρ1EM, but potently potentiate the double I328N/W349M mutant^15,53^. Thus, targeted mutations at and around the membrane-sensitive W349 residue controlled not only the potency but also the modulatory valence of this drug. To probe the potential of this scaffold for medicinal chemistry, we then measured modulation of EC_20_-GABA currents in both ρ1EM and α5β3EM by six loreclezole derivatives, including the triazole fungicide penconazole and five synthetic analogs (Figures 5E and S7H–I). Penconazole, which contains a saturation and propyl substitution in place of the 2-chloro vinyl backbone of loreclezole, appeared inactive at ρ1EM, while retaining potentiation at α5β3EM. Conversely, 6-(2,4-dichlorophenyl)-[1,2,4]triazolo[3,4-b][1,3,4]thiadiazole (compound 5, in which the triazole is fused to a thiadazole ring), retained inhibition of ρ1EM, but lost modulatory effect at α5β3EM. These results support the potential for engineering potent GABA_A_R-subtype selectivity based on differential loreclezole interactions, and further highlight the relevance of the membrane-sensitive intersubunit pocket in GABA_A_R modulation.

### Zinc ions reverse channel activation by GABA

Whereas previous attempts to study ρ1EM in lipid nanodiscs with Zn^2+^ were hampered by persistent sample aggregation, liposomal conditions allowed for cryo-EM data collection with up to 50 μM ZnCl_2_. At concentrations <100 μM, Zn^2+^ has been shown to reduce apparent GABA affinity for ρ-type GABA_A_Rs, while higher concentrations may reduce GABA efficacy^25^. For ρ1EM, 50 μM ZnCl_2_ substantially and reversibly reduced the amplitude of currents induced by 50 μM GABA in oocytes (Figure 5C). Therefore, we expected a majority of channels to adopt an inhibited conformation. Indeed, although sample quality was lower than in Zn^2+^-free conditions, we were able to reconstruct a map from outward-facing particles in an apparent resting-like state (Figure 1C).

Zinc ions have been shown to inhibit other GABA_A_Rs by blocking the channel pore^15,37^, but appear to operate by a distinct mechanism in the ρ subfamily. In ρ1EM, Zn^2+^ binds at the ECD interface, coordinated by H162 on the principal face of one subunit and by E106 and D240 on the complementary face of the neighboring subunit (Figures 5A and S6A). H162 has been shown to be essential for Zn^2+^ inhibition of ρ1, and among GABA_A_R subtypes it is specifically found in ρ1–3 subunits (Figure 5B). Zn^2+^ does not directly occupy the orthosteric site, though it is located 4 Å from the hydroxyl moiety of loop-C residue Y262, a contributor to the aromatic box coordinating the GABA amino group (Figure 5A).

Overlay of outward-facing liposomal ρ1EM structures determined with and without Zn^2+^ revealed subtle differences in the Zn^2+^-coordination site. H162, E106, and Y262 were all displaced towards the Zn^2+^ ion in the inhibited structure, relative to their positions in the presence of GABA alone. Conversely, the presumably ionic side chains of R270 and D240 were relatively displaced away from the Zn^2+^ ion. Although the cryo-EM sample contained equal concentrations of GABA and Zn^2+^, no clear density could be assigned to GABA in the Zn^2+^-bound structure (Figure S6B), suggesting that Zn^2+^ binding at least partially disrupts GABA binding. Such disruption may be attributed in part to allosteric stabilization of a resting-like state, which is presumed to bind GABA with lower affinity than activated states^7,55^. However, GABA has previously been resolved in the context of a resting-like ρ1EM pore, for example in the presence of the transmembrane inhibitor estradiol^29^, indicating that pore closure alone does not preclude GABA binding. Zinc ions may also perturb electrostatics of the GABA site, including the capacity of Y262 to mediate cation-π interactions (Figure 5D). Furthermore, if GABA were superimposed from Zn^2+^-free to Zn^2+^-bound structures, its charged amino group would lie within 8 Å of the zinc ion (Figure 5E), suggesting direct electrostatic repulsion between the two ligands. Compared to the previously determined apo state, no counter-clockwise rotation of the ECD was observable in the Zn^2+^-bound structure, in contrast to the characteristic >6° rotation in the GABA-bound structure (Figure 5F). Thus, the structure with Zn^2+^ supports a primarily competitive nature of Zn^2+^ inhibition at physiologically relevant concentrations.

## DISCUSSION

Structures reported here for multiple GABA_A_R subtypes in the context of various ligands and membrane mimetics shed new light on the gating landscape of these therapeutically critical ion channels, including previously unreported states of ρ1. Persistent questions in GABA_A_R structural pharmacology have especially concerned the elusive nature of the open state(s). Particularly for ρ1 GABA_A_Rs, it has been surprising that past structural studies have not captured a definitive open conformation, despite the slow kinetics and limited desensitization of this subtype^16,21,23^. In this regard, the expanded state captured here offers a potentially valuable testable model for channel conduction. It is provocative that this state has been captured thus far only in the context of inward-facing liposomal particles, where membrane geometry appears to bias the equilibrium towards opening, particularly at the lower-leaflet desensitization gate. Physiological relevance of the open ρ1EM structure is consistent with previous ion-selectivity studies ^40^, and with structural homology to previously reported models of the α5β3 GABA_A_R^4^and α1 GlyR^43,44^. However, our understanding of this state remains preliminary, limited by its relatively low resolution and apparent instability in simplified planar bilayer simulations.

Liposomes associated with our resolved particles were far smaller in diameter, and thus had exaggerated geometric properties including curvature around receptors in either inward or outward orientations, than would be expected in a native neuronal environment. Therefore, the physiological relevance of either orientation was not initially clear. The inward orientation appears to be necessary to stabilize the open conformation of ρ1EM under our experimental conditions, but is unlikely to be relevant to gating in a physiological context. These results hint at the existence of a yet-unknown factor that stabilizes the open conformation of these receptors in the cell. Identification of such a stabilizing factor could also improve the resolution of the open state, which remains low despite similar particle numbers as the desensitized conformation. Previous structural studies of pLGICs have been aided by functional measurements of purified receptors^18,19,44,56^, though the low unitary conductance of ρ-type receptors makes such measurements extremely difficult^55^. It will be critical in future work to probe the potential stability of this state in physiologically relevant environments, and validate its functional contribution to the gating landscape of ρ1 or related receptors. Of particular interest may be interactions with specific lipids, and/or physical properties of asymmetric bilayers, which may influence state selection under physiological versus cryo-EM conditions.

This work expands on a growing body of evidence for sensitivity of membrane proteins to properties of the lipid bilayer or its experimental mimetics. Notably, recent studies of the cation-selective pLGIC ELIC also reported structures in liposomes in multiple orientations with respect to the membrane^19^. Similar to ρ1EM, and to other liposomal structures such as that of OSCA^57^, resolution was consistently higher for receptors inserted in the presumed native outward-facing topology. However, no structural differences were evident between the topologies under any of the conditions tested. Unlike in our ρ1 GABA_A_R, desensitization in ELIC appears to be driven by (re-)closure of the 9’ gate, rather than contraction at the lower membrane leaflet. Idealized diameters around the ELIC TMD also show less dependence on receptor conformation, possibly associated with lesser dependence of the free energies of different functional states on membrane geometry.

Orientation-dependent conformational preferences have previously been observed in the mechanosensitive channels Piezo and OSCA reconstituted in liposomes, where changes in membrane curvature or tension surrounding the protein drive channel gating^47,50,57^. The Piezo channel exhibits a particularly dramatic difference in idealized sphere diameters around the TMD depending on protein conformation^47,50,58–60^. We observed a comparatively smaller difference in idealized diameters around open versus desensitized states of ρ1EM, suggesting its mechanosensitivity is limited. The orientation dependence of ρ1EM states may be exaggerated by extreme curvature in the small liposomes used for structure determination. Indeed, separation of particles by liposome size did not resolve global differences in receptor conformation, though it did reveal modifications to an allosteric modulation pocket. We expect the analytical approaches demonstrated here to be even more useful in future structural studies of mechanosensitive channels. Future adaptations may also enable sorting of particles by membrane thickness and other properties observable in the raw micrographs.

Whereas global conformations of ρ1EM in the native outward-facing orientation did not differ across different liposome sizes, the high resolution of these reconstructions allowed us to observe local rearrangements at the subunit interface. In particular, subtle rearrangements of W349 in liposomes of various sizes controlled access to a cavity at the subunit interface in the TMD at an analogous position as the anesthetic binding pocket in heteromeric GABA_A_Rs. However, displacement of W349 from the interfacial position could be driven not only by extreme curvature in small liposomes, but also by binding of the allosteric modulator loreclezole^24^. Thus, binding energy from drugs targeting this site could drive conformational changes to modify the landscape of ρ1EM gating, and could be exploited to develop subtype-selective allosteric modulators. Whereas selective inhibitors have been developed for ρ-type GABA_A_Rs, we are aware of no selective potentiators for this subtype, opening a potentially important avenue for therapeutic development.

Modulation of channel activity by Zn^2+^ is prevalent in the pLGIC family, and thought to tie channel activity to release of Zn^2+^-containing glutamatergic vesicles^61^. Whereas Zn^2+^ sites have been uncovered on related pLGICs^15,37,62,63^, the site we observe on ρ1EM appears to be specific to ρ-type GABA_A_Rs. Binding of Zn^2+^ adjacent to the orthosteric site reverses the activation of receptors in our liposome samples and electrophysiological recordings, even at high GABA concentrations. This activity is consistent with a competitive inhibitory mode previously described at low concentrations of Zn^2+^ ^25^. Interestingly, higher concentrations (>100 μM) have been associated with a noncompetitive mode of inhibition^25^, though these were incompatible with structure determination in our hands. Still, given that free Zn^2+^ concentrations are unlikely to exceed 100 μM in the body, the site observed in our liposomal structure likely represents a physiologically relevant binding site in these receptors.

Taken together, this work reveals resting-like, open, and desensitized structures of a human ρ1 GABA_A_R in liposomes, suggesting endpoints in the gating cycle and their sensitivity to membrane properties. Alternative conformations of the channel pore and allosteric pocket offer insights into channel gating, a potential scaffold for pharmacological modulation of a subtype resistant to nearly all classical GABA_A_R drugs, and a starting point for systematic studies of the influence of lipid environments on channel gating.

## METHODS

### Protein expression and purification

The human ρ1EM GABA_A_R construct (Addgene: #213072) was expressed and purified as previously described with minor modifications^16^. Baculovirus encoding the ρ1EM GABA_A_R was used to transduce 2L of Expi293F cells at 3% v/v virus-to-cell culture at a cell density of 2.5 × 10^6^ cells/mL. After 16 h incubation at 37°C, 5 mM sodium butyrate was added to cultures and flasks were moved to 30°C to improve yield. Cells were harvested 72 h post-transduction and washed with phosphate buffered saline before being flash-freezing in liquid nitrogen. All steps of protein purification were performed at 4°C or on ice. Cell pellets (∼38 g wet mass) from 2 L culture were resuspended in 100 mL resuspension buffer (300 mM NaCl, 40 mM HEPES pH 7.5 and 2 cOmplete protease inhibitor tablets (Roche)) and sonicated to lyse cells. Membrane pellets were harvested by centrifugation at 50,000 x g for 45 min. The membrane pellet was resuspended in 100 mL 2X solubilization buffer (600 mM NaCl, 80 mM HEPES, pH 7.5) and stirred to homogenize. Solubilization was initiated by addition of 100 mL 2X detergent mixture (4% β-dodecylmaltoside (DDM), 0.2% cholesteryl hemisuccinate) and stirred for 2 h and 30 min. Insoluble debris was pelleted by centrifugation at 50,000 x g for 45 min. The supernatant was applied to 4 mL Streptactin Superflow resin (IBA) that was previously equilibrated in Buffer A (300 mM NaCl, 20 mM HEPES, 0.02% DDM, pH 7.5) and batch-bound with gentle stirring for 90 min. Resin was washed with 30 column volumes of Buffer A and eluted using 4 column volumes Buffer A supplemented with 10 mM desthiobiotin (Sigma). The affinity-purified protein was concentrated and further purified by gel-filtration chromatography on a Superose 6 increase 10/300 column (Cytiva) with a mobile phase of 100 mM NaCl, 20 mM HEPES, 0.02% DDM, pH 7.5. Peak fractions were pooled and concentrated to 6 mg/mL prior to use in liposome reconstitution.

Nanodisc samples were expressed and purified similarly as above with the exception that LMNG/CHS mixture was substituted for DDM as previously described. Saposin was purified following previously published protocols, concentrated to 10 mg/mL and frozen until use^64^. The SapA (saposin) expression plasmid was a gift from Salipro Biotech AB.

### Liposome reconstitution

The liposome reconstitution method was adapted from previously published methods for other pentameric ligand-gated ion channels^18,19,32–34^. Lipids (10 mg POPC, 5 mg POPE, 5 mg POPG) were dissolved in 1 mL chloroform, then dried to a film under nitrogen stream. To further remove residual chloroform, the dried film was incubated overnight in a vacuum desiccator at room temperature. The lipid film was resuspended in 20 mM HEPES pH 7.5, 100 mM NaCl, 2% sodium cholate at 10 mg/ml, and sonicated for 15 min in a bath sonicator to clarify. The lipid solution was diluted to 5 mg/ml to 1% cholate using detergent-free buffer (20 mM HEPES, 100 mM NaCl, pH 7.5) and centrifuged for 5 min at 10,000 x g prior to use.

The lipid mixture (100 μL) and purified protein (40 μL) prepared above were mixed in a tube and GABA was added to 50 μM from a 10 mM stock on ice for 1 h. During this time, 8 kDa cutoff membrane dialysis tubes were washed with distilled water. Following incubation on ice, the lipid-protein mixture was transferred to a dialysis tube and dialyzed against 17 mL buffer without detergent (20 mM HEPES, 100 mM NaCl pH 7.5, 50 μM GABA) for 6 days, stirring at 4°C in a cold room. The 17 mL buffer without detergent was replaced every 24 h.

Following 6 days of dialysis, the mixture was passed 3 times through a 27 G needle to homogenize. Homogenized samples were centrifuged at 10k x g for 5 min. The pellet from centrifugation was very green and chalky in appearance, suggesting that both lipids and protein were pelleted. To break liposomes down to smaller, more soluble sizes, the mixture was rehomogenized by pipetting and passages through a 27 G needle, then sonicated 3 times for 2 min each round in a bath sonicator. Following final sonication, the sample was centrifuged again for 5 min at 10k x g. The pellet from this step was roughly 90% smaller than the initial pellet from centrifugation. The resuspended proteoliposomes were concentrated to around 60 μL using a 100 kDa cutoff spin concentrator by centrifugation at 10k x g.

### Nanodisc reconstitution

Purified protein was concentrated to ∼3 mg/ml for nanodisc reconstitution. For the reconstitution of receptors into nanodiscs, purified receptor, saposin and porcine polar brain lipids (Avanti) were mixed at the molar ratio 1:15:150 and left on ice for 1 h. Bio-Beads SM-2 resin (Bio-Rad) were added to initiate nanodisc formation, and the mixture was incubated overnight at 4°C on a nutator. Approximately 16 h following biobead addition, the supernatant was collected and injected in a Superose 6 Increase column with buffer containing 20 mM HEPES, pH 7.5, 100 mM NaCl. Peak fractions were pooled and concentrated to ∼1 mg/mL (α5β3EM) or 5 mg/mL (ρ1EM).

### Grid preparation and electron microscopy imaging

Quantifoil R 2/2 Au grids were glow discharged at 40 mA for 60 s before use. To improve liposome distribution in grid holes, samples were applied twice to each grid. Following the first application of 3 μL, grids were incubated for 3 min at 22°C in 95% humidity in a Vitrobot Mark IV (Thermo Fisher Scientific). Excess liquid was blotted away for 3 s at force 3 before a second 3 μL was applied. Following the second application, excess liquid was blotted after a 30 s wait time using force 3 for 2 s before being plunge-frozen in liquid ethane. Samples for nanodisc samples containing loreclezole were prepared using Quantifoil R 1.2/1.3 grids glow discharged as above. Only a single application was performed before blotting for 3 s at force 0.

Cryo-EM data were using a Titan Krios (Thermo Fisher Scientific) electron microscope collected at 300 kV operating at a 15 e^-^/px/s flux and a magnification corresponding to 0.85 (GABA-only) or 0.648 Å/px (GABA+ZnCl_2_) fitted with a K3 Summit detector (Gatan) using EPU automated collection software (Thermo Fisher Scientific). Micrographs were recorded over a period of 1-1.4 s divided into 40 frames for a total dose of 44 or 50 e^-^/Å^2^.

### Cryo-EM data processing

Dose-fractionated images were binned by 2 in EPU during data collection. Gain normalization and beam-induced motion correction was performed in Relion 5.0^65,66^. Contrast transfer functions (CTFs) were estimated on the motion-corrected micrographs with CTFFIND4.1^67^. About 1000 particles were manually picked from each dataset and sorted using 2D classification to facilitate training a model for automatic picking in Topaz 0.2.5^68^. Particles picked by the initial Topaz model were classified, and used for retraining the model. Picking and retraining was repeated once more before generating the final picking models. Picked particles were binned 4x4 and subjected to multiple rounds of 2D classification in Relion 5.0 to remove empty membranes and particles on carbon. Classes with recognizable channel features were re-extracted and centered following correction of alignment offsets. These particles were used to generate initial models in Relion that were used to seed 3D classification. Further processing including 3D classification without alignment, CtfRefinement, and Bayesian polishing, was used to improve resolution before final refinements using Blush regularization^66^. Processing of nanodisc samples containing loreclezole were performed similarly as above with the exception that no training of Topaz was performed and the pretrained model was used for particle picking.

For separation of the rotameric state of W349 in the outward-facing maps, a total of 20 rounds of 3D classification were performed using 2 classes, maximum resolution of 3.5 Å, and regularization value of 500. In 18 out of 20 replicates, this classification produced maps with clearly distinct densities at W349 and were used for further analysis while 2 replicates did not show clear differences in this region and were discarded. Consensus particle stacks were generated for the W349 downward class by selecting particles that appeared in this class in at least 6 of the 18 replicates. All other particles were grouped into the W349 upward class.

Following sorting of particles by liposome size, particle stacks were refined using the unsorted density map as an initial reference after lowpass filtering at 5 Å and only searching local angles.

### Determination of liposome size from electron micrographs

To determine the diameter of all protein-containing liposomes, we developed a deep learning-based image analysis framework called MembraneFinder that performs an automated binary segmentation of lipid membranes from single-projection cryo-EM images [ref to preprint]. The pre-processing, convolutional neural network inference (based on a U-Net++ architecture) and post-processing steps utilizing the framework are summarized below. The analysis was implemented in PyTorch and was optimized for high-throughput processing and GPU acceleration. A detailed description of how MembraneFinder was developed and trained can be found in [ref to preprint].

### Preprocessing

Preprocessing steps were applied to ensure consistent inputs for the MembraneFinder model. First, a background correction step was performed to remove brightness variations across the image. The image dataset, originally collected at a pixel size of 0.82 Å, was then rescaled (downsampled) to match the spatial resolution used during model training (∼2.7 Å). Next, a light Gaussian smoothing was applied to reduce sensitivity to small-scale noise, and the image intensity values were normalized to zero mean and unit variance to ensure uniformity across the dataset.

### Model Inference

Each image was divided into smaller overlapping patches of 256×256 pixels, with 25% overlap between adjacent patches to reduce boundary artifacts. Each patch was then independently processed by the MembraneFinder model to generate a probability map representing the likelihood of a pixel belonging to a membrane region. A Hann window weighting function was used to smoothly merge overlapping predictions. The generated probability map was converted into a binary mask by using a threshold of 0.5. Connected pixels were represented as distinct regions, with their pixel coordinates extracted and grouped under unique identifiers. The final output was exported as CSV files containing contour IDs and corresponding pixel coordinates for further quantitative analysis. Using the particle coordinates obtained from the RELION-generated .star file, each particle was assigned to the nearest segmented object based on spatial proximity using k-d tree. The coordinates of the assigned object were then used to fit a circle, from which the object diameter was estimated. Particles were subsequently grouped according to the diameters of their associated objects, and new .star files were generated for particles belonging to user-defined diameter bins.

### Model building and visualization

Previously deposited models were used as initial models for ρ1EM^16^ and α5β3EM^15^ and fit into unsharpened density maps using Isolde^41^ and Coot^69^. Several iterations of model optimization with real-space refinement in PHENIX^70^ were followed by manual adjustments to improve fits and reduce clashes in Isolde and Coot. MolProbity was used to validate final structures. Pore-radius profiles were computed with the channel annotation package (CHAP) version 0.9.1 in Gromacs 2018^71^. Hydrophobic estimates were performed using MLPP^72^ in ChimeraX^73^. Cavity analysis was performed using the KVFinder^51^ plugin in ChimeraX. All structure figures were prepared using UCSF ChimeraX^73^.

### Prediction of local membrane thickness and idealized sphere diameter

We computed the predicted local membrane thickness and idealized sphere diameter from atomic coordinates using a custom script supplied in the Zenodo deposition. The center of geometry (r_COG_ ) and principal axes (*u_x_^*, *u_y_^*, *u_z_^*) are computed from CA atoms on membrane-facing helices using MDAnalysis^74,75^. For ρ1EM, the helix ranges were defined as M1=281-304, M3=343-366, M4=456-478. For all residues on each helix, the distance of the CA atom relative to the helix center of geometry (*d*) along the helical axis was computed as the dot product of the vector between the CA atom and the helical center of geometry (*r_j_*^ – *r_cog_*^^^) and the vector corresponding to the third principal axis (*u_z_*^^^):

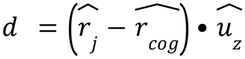

The thickness of each helix (*h*) was computed as the difference between the maximum and minimum values of *d* for each helix. Membrane thickness (t_M_) was defined as the average thickness values across all 15 membrane-facing helices, with the reported error corresponding to the standard deviation. Idealized inner (E_i_) and outer (E_o_) end points for each helix were computed from the centers of geometry (r_cog_), helix thickness (ℎ), and third principal axis (*u_z_*^^^) for further calculations below according to the equations:

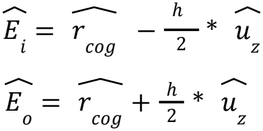

To predict the diameter of an idealized sphere associated with each tapered structure, we used two concentric spheres with a center *C*=(x_c_, y_c_, z_c_), inner radius *R_inner_*, and *R_outer_* = *R_inner_* + t_M_. The Broyden–Fletcher–Goldfarb–Shanno (BFGS) algorithm is used to minimize the combined objective function with free parameters corresponding to the center of the spheres (*C*^) and radius of the inner sphere (R_i_). The three metrics of the combined objective function measure the deviation between: 1) the inner end points of each helix and the surface of the inner sphere, 2) the outer end points of each helix and the surface of the outer sphere, and 3) the unit vector normal to the surface of the inner sphere (*v̄_j_*) and the third principal axis of each helix (*û_z,j_*) all summed across the 15 membrane-facing helices according to the equation:

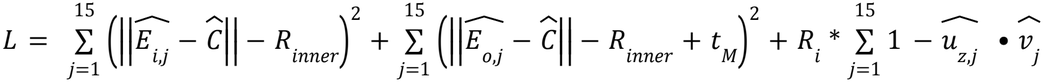

Note that the third component is scaled by a factor of *R_i_* to balance the contribution of the angular and positional displacements.

The initial guess for *R_i_* was 150 Å while the initial guess for *Ĉ* was set at the center of geometry of all 15 helices, with the z-component shifted −150 Å. Fits were performed for both orientations of the protein in the membrane by swapping the inner and outer end points and using an initial guess for *Ĉ* shifted by +150 Å in z. Only the orientation with lower error was reported in the figures above.

### Molecular dynamics simulations

Simulation systems were prepared in a symmetric membrane that mimics the cryo-EM conditions with a membrane composed of POPC, POPE, and POPG at a 2:1:1 ratio using the Membrane Builder module of CHARMM-GUI. Each system was solvated with TIP3P water and neutralized in 100 mM NaCl and protonated according to pKa calculations for pH 7.5, generating systems containing ∼315,000 atoms each, with dimensions of 130 × 130 × 170 Å^3^. To allow for better sampling in the complex lipid environment, four replicas were prepared by separate runs through CHARMM-GUI^76^. Following the default CHARMM-GUI settings, each system was energy minimized and then relaxed in simulations at constant pressure (1 bar) and temperature (303.15 K) for 50 ns with backbone restraints of 50 kJ/mol/nm^2^. For unrestrained simulations, production runs of 500 ns were launched following equilibration of each replicate. For relaxation of structures following density fitting simulations, 40 ns simulations were performed where positional restraints on backbone atoms were progressively dropped (1000, 800, 600, 400, 200, 100, 50, 0 kJ/mol/nm^2^) every 5 ns. MD simulations were performed in GROMACS-2025^77,78^ using CHARMM36m force field parameters for proteins and lipids. The force field parameters for GABA were generated using the CHARMM General Force Field (CGenFF) in CHARMM-GUI^76,79,80^. NBFIX parameters were used to improve modeling of cation-π interactions that are important for GABA binding^81^. Periodic boundary conditions were employed in all three dimensions and bonded and short-range nonbonded interactions were calculated every 2 fs. The long-range electrostatic interactions were calculated with particle mesh Ewald (PME)^82^ using a grid density of 0.1 nm^−3^. A force-based smoothing function was employed for pairwise nonbonded interactions at 1 nm with a cutoff of 1.2 nm. Interaction pair lists were evaluated and updated every 20 steps using a cutoff of 1.2 nm for searches. Temperature coupling was maintained at 303.15 K with the v-rescale algorithm^83^ and constant pressure was set at 1 bar using the c-rescale algorithm^84^.

Prior to density-fitting simulations, the map was aligned to the simulation box and resampled to match the simulation system’s dimensions to prevent artifacts from overlap across the periodic boundary conditions. Cross-correlation was used to assess the model-to-map fit during the simulation based on the backbone heavy atoms^85^. Adaptive force scaling was used to tune the weight of the density fitting potential relative to the chemical potential^39^. As a result, simulations crash upon convergence of the model-to-map fit as the applied density potential overwhelms the chemical potential. To avoid analysis of artifacts resulting from extreme applied fitting potentials, the final 10% of simulation trajectories were omitted from analyses. The cross-correlation plots indicate the fits had all converged at this point, shown by a plateau cross-correlation value by the end of the analyzed window.

### Electrophysiology

*Xenopus* oocytes were purchased from Ecocyte Bioscience. All constructs used in electrophysiology were in pUNIV to optimize expression in Xenopus oocytes as previously described^86^. Mutations were introduced into ρ1EM by methods analogous to QuikChange mutagenesis (Agilent). Plasmids were linearized using KpnI, and RNA was produced and polyA tail was added by *in vitro* transcription using the mMessage mMachine T7 Ultra transcription kit (Ambion) following the manufacturer protocols. Stage-IV oocytes from *Xenopus laevis* frogs (Ecocyte Bioscience) were injected with 10 ng RNA (ρ1EM and mutants) or a mixture of 20 ng α5EM+β3EM at a 1:1 mass ratio. Injected oocytes were incubated for 3–4 days at 13 °C in incubation media (88 mM NaCl, 10 mM HEPES, 2.4 mM NaHCO3, 1 mM KCl, 0.91 mM CaCl2, 0.82 mM MgSO4, 0.33 mM Ca(NO3)2, 2 mM sodium pyruvate, 0.5 mM theophylline, 0.1 mM gentamicin, 17 mM streptomycin, 10,000 u/L penicillin, pH 7.5) before use in two-electrode voltage clamp measurements.

For recordings, glass electrodes were pulled to give a resistance of 0.5–1.5 MΩ and filled with 3 M KCl. The membrane potential of injected oocytes at −70 mV with an OC-725C voltage clamp (Warner Instruments) and oocytes were maintained under constant perfusion with Ringer’s solution (123 mM NaCl, 10 mM HEPES, 2 mM KCl, 2 mM MgSO4, 2 mM CaCl2, pH 7.5) at a flow rate of approximately 1.5 mL/min. Buffer exchange was performed by manually transferring the inlet of the perfusion system into a new buffer. Currents were digitized at a sampling rate of 2 kHz and lowpass filtered at 10 Hz during data acquisition using an Axon CNS 1440A Digidata operated using pCLAMP 10 (Molecular Devices). ZnCl_2_ (50 mM) and GABA (10 mM) stock solution were prepared by dissolving compounds in Ringer’s solution while all other compounds were dissolved at 10 mM in DMSO.

## DATA AVAILABILITY

All unique/stable reagents generated in this study are available from the corresponding author, Erik Lindahl, without restriction. Cryo-EM density maps have been deposited in the Electron Microscopy Data Bank under accession numbers EMD-58470 (ρ1EM GABA-bound, outward orientation, W349 up conformation in liposomes), EMD-58472 (ρ1EM GABA-bound, outward orientation, W349 down conformation in liposomes), EMD-58473 (ρ1EM GABA-bound, inward orientation in liposomes), EMD-58475 (ρ1EM Zn-bound, outward orientation in liposomes), EMD-59378 (α5β3EM bound to GABA and loreclezole), EMD-51118 (ρ1EM bound to GABA and loreclezole), EMD-51117 (ρ1EM bound to loreclezole), EMD-100064 (ρ1EM GABA-bound, outward orientation, 17.5 to 20.5 nm liposome diameter), EMD-100065 (ρ1EM GABA-bound, outward orientation, 18 to 21 nm liposome diameter), EMD-100066 (ρ1EM GABA-bound, outward orientation, 20.5 to 23.5 nm liposome diameter), EMD-100068 (ρ1EM GABA-bound, outward orientation, 21 to 24 nm liposome diameter), EMD-100069 (ρ1EM GABA-bound, outward orientation, 23.5 to 26.5 nm liposome diameter), EMD-100070 (ρ1EM GABA-bound, outward orientation, 24 to 27 nm liposome diameter), EMD-100071 (ρ1EM GABA-bound, outward orientation, 26.5 to 29.5 nm liposome diameter), EMD-100072 (ρ1EM GABA-bound, outward orientation, 27 to 30 nm liposome diameter), EMD-100073 (ρ1EM GABA-bound, outward orientation, 29.5 to 32.5 nm liposome diameter), EMD-100074 (ρ1EM GABA-bound, outward orientation,30 to 33 nm liposome diameter), EMD-100075 (ρ1EM GABA-bound, outward orientation, 32.5 to 35.5 nm liposome diameter), EMD-100076 (ρ1EM GABA-bound, outward orientation, 33 to 36 nm liposome diameter). Model coordinates have been deposited in the Protein Data Bank under accession numbers 31KB (GABA-bound, outward orientation, W349 up conformation in liposomes), 31KC (ρ1EM GABA-bound, outward orientation, W349 down conformation in liposomes), 31KD (ρ1EM GABA-bound, inward orientation in liposomes), 31KE (ρ1EM Zn-bound, outward orientation in liposomes), 33DU (α5β3EM bound to GABA and loreclezole), 9G7B (ρ1EM bound to GABA and loreclezole), 9G7A (ρ1EM bound to loreclezole). Motion-corrected micrographs have been deposited to EMPIAR under accession number EMPIAR-14120 (ρ1EM in liposomes with 50 μM GABA). Molecular dynamics simulations trajectories and analysis notebooks have been uploaded to Zenodo at https://doi.org/10.5281/zenodo.22913842. Source data for all figures are provided with this paper.

## ACKNOWLEDGEMENTS

We thank Mathieu Coinçon and members of Molecular Biophysics Stockholm for feedback on the project and manuscript, and staff at the Swedish National Cryo-EM Facility at Scilifelab for data collection and support. The megabody used in structure determination of α5β3EM was provided by Jan Steyaert and Els Pardon. The data were collected at the Cryo-EM Swedish National Facility, funded by the Knut and Alice Wallenberg, Family Erling Persson and Kempe Foundations, SciLifeLab and Stockholm University. J.C. was supported by an EMBO Postdoctoral Fellowship (ALT-542-2021), C.F. by grant FV-5.1.2-0523-19 from Stockholm University, R.J.H. and E.L. by grants from the Knut and Alice Wallenberg Foundation (2023.0254), the Swedish Research Council (2019-02433, 2021-05806) and the Swedish e-Science Research Center.

