## Supplementary Figures for "Cryo-EM of proteoliposomes enables discovery of multiple ρ1-GABA_A_ receptor states"

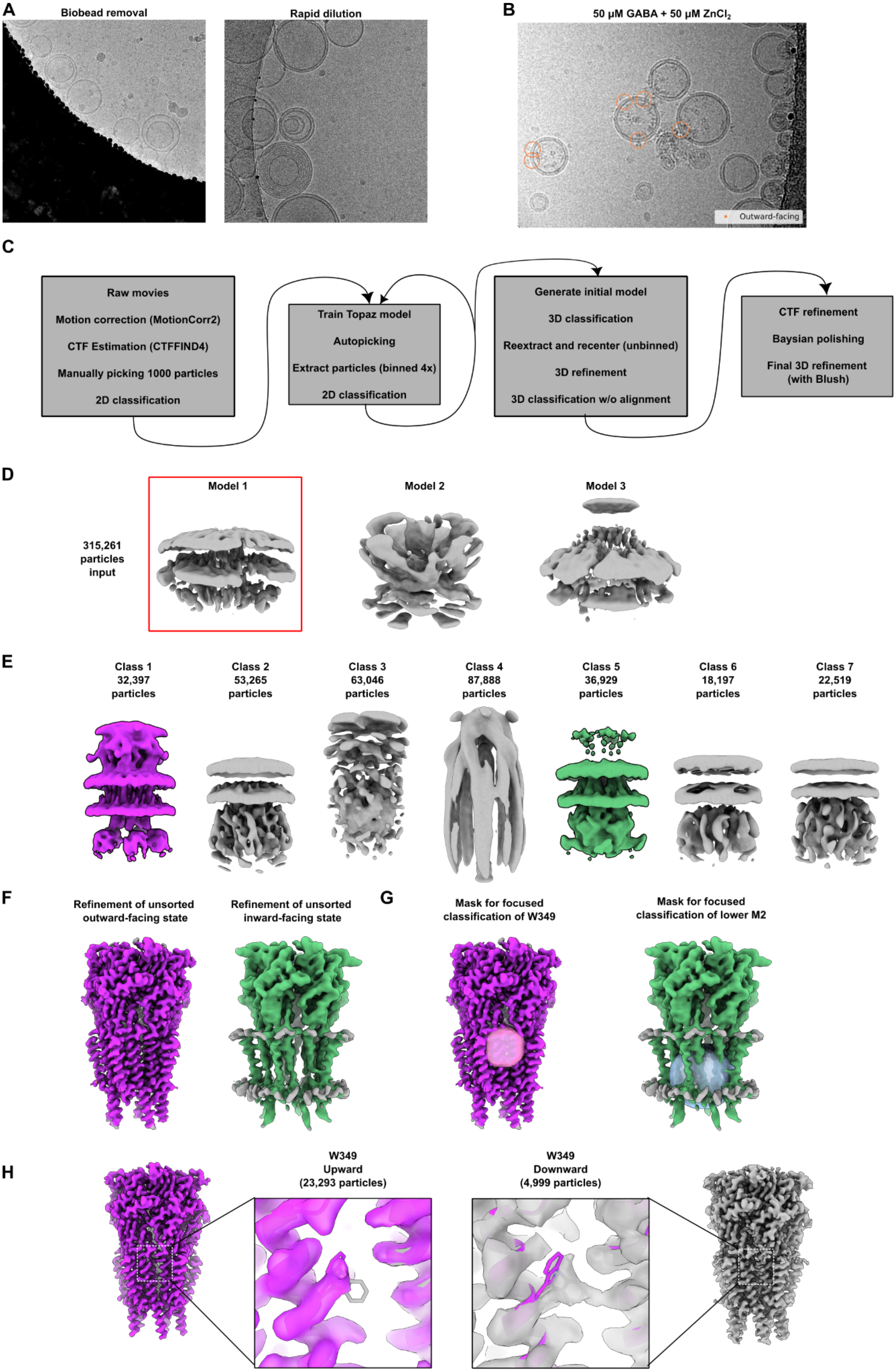

A
Biobead removal
Rapid dilution
B
50 µM GABA + 50 µM $ZnCl_2$
Outward-facing
C
Raw movies
Motion correction (MotionCorr2)
CTF Estimation (CTFFIND4)
Manually picking 1000 particles
2D classification
Train Topaz model
Autopicking
Extract particles (binned 4x)
2D classification
Generate initial model
3D classification
Reextract and recenter (unbinned)
3D refinement
3D classification w/o alignment
CTF refinement
Baysian polishing
Final 3D refinement (with Blush)
D
315,261 particles input
Model 1
Model 2
Model 3
E
Class 1 32,397 particles
Class 2 53,265 particles
Class 3 63,046 particles
Class 4 87,888 particles
Class 5 36,929 particles
Class 6 18,197 particles
Class 7 22,519 particles
F
Refinement of unsorted outward-facing state
Refinement of unsorted inward-facing state
G
Mask for focused classification of W349
Mask for focused classification of lower M2
H
W349 Upward (23,293 particles)
W349 Downward (4,999 particles)

**Figure S1: Liposome reconstitution and cryo-EM processing workflow**

A) Example micrographs showing low efficiency of liposome reconstitution using biobeads (left two) or rapid dilution (right two) for detergent removal.

B) Processing steps leading to structure determination of ρ1EM in liposomes. For parameters including particle numbers, map resolution, and model resolution, see Table 1. C) Example initial models produced from Relion from the GABA only dataset. The red box indicates the model used as a reference during 3D classification. D) Initial 3D classes of ρ1EM in liposomes for the GABA only dataset. Maps colored gray were not used for further analysis while the magenta and green classes were used for further refinement of the outward- and inward-facing states, respectively. F) Masks used for focused classification of the W349 rotameric state in the outward-facing map (left) and improvement of the density of the lower M2 of the inward-facing map (right). G) Final maps for the upward (left) and downward (right) rotameric states of W349 in the outward-facing particles. Zoomed views at the center show the densities overlaid with the atomic models for the upward (magenta) and downward (gray) rotamers.

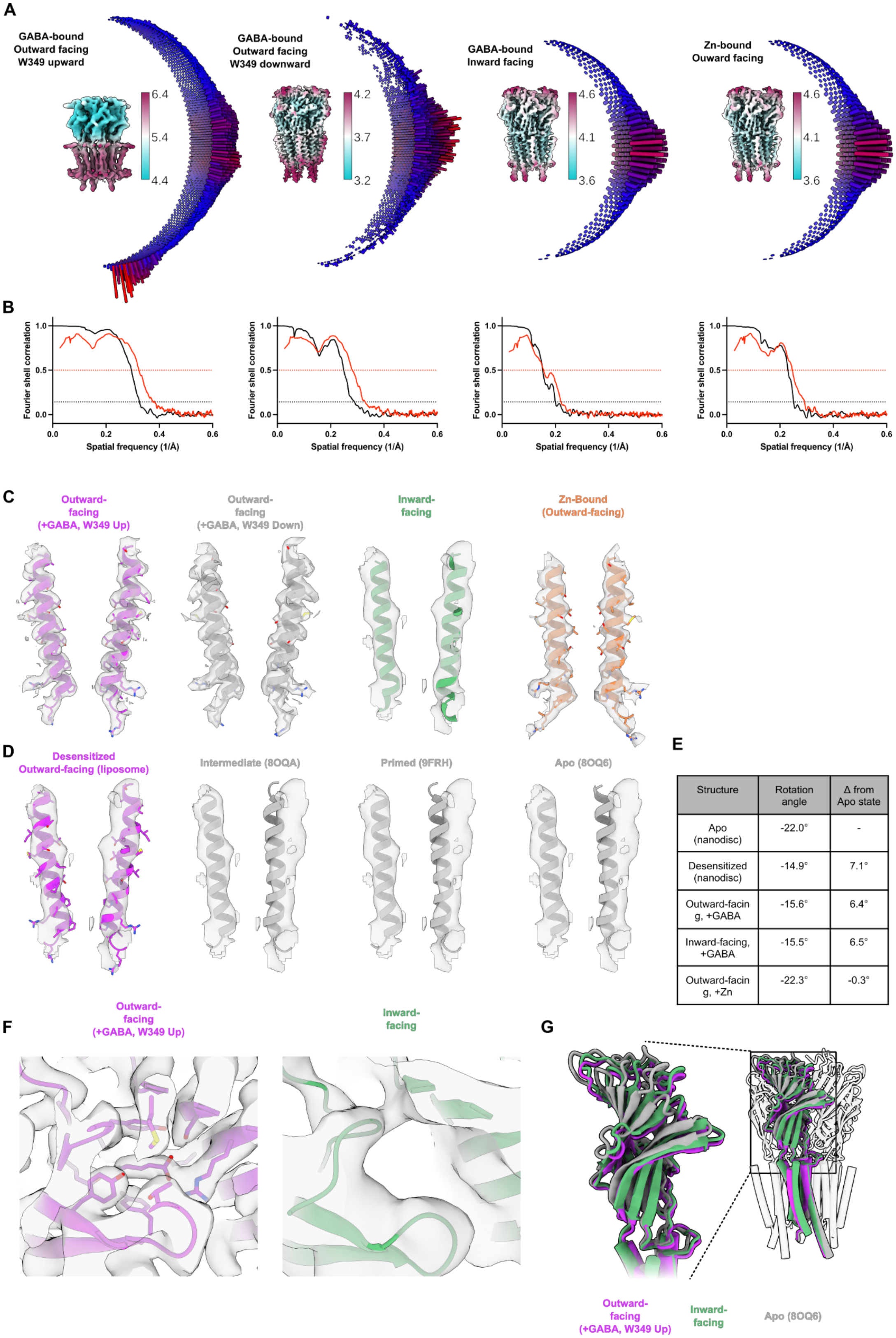


**E**

| Structure | Rotation angle | Δ from Apo state |
| --- | --- | --- |
| Apo (nanodisc) | -22.0° | - |
| Desensitized (nanodisc) | -14.9° | 7.1° |
| Outward-facing, +GABA | -15.6° | 6.4° |
| Inward-facing, +GABA | -15.5° | 6.5° |
| Outward-facing, +Zn | -22.3° | -0.3° |

**Figure S2: Map and model parameters for structures of ρ1EM in liposomes**
A) Maps for the four deposited models colored by local resolution according to the scale at the lower right. Semicircular histogram shows the orientation distribution of particles used in refinement. B) Half-map (black) and model-to-map FSC curves (red) for each of the deposited structures from this work. C) M2 helices overlaid with cryo-EM density shown as transparent surface for models and maps produced in this work. No side chains are shown for the inward-facing model, as these were not clearly resolved nor included in the deposition. D) Comparison of cryo-EM densities for the M2 region of the inward-facing map, shown as transparent surface overlaid with previously published models of ρ1EM in different conformations. E) Zoomed view of an overlay of the density map (transparent surface) and model (colored cartoon) in the GABA-binding site in ρ1EM in liposomes in outward-facing (left) and inward-facing (right) orientations. F) Overlay of models for apo ρ1EM in nanodiscs (gray) with liposome structures in outward (magenta) and inward (green) orientations aligned by their TMDs. Inset at right shows position of view relative to the full channel.

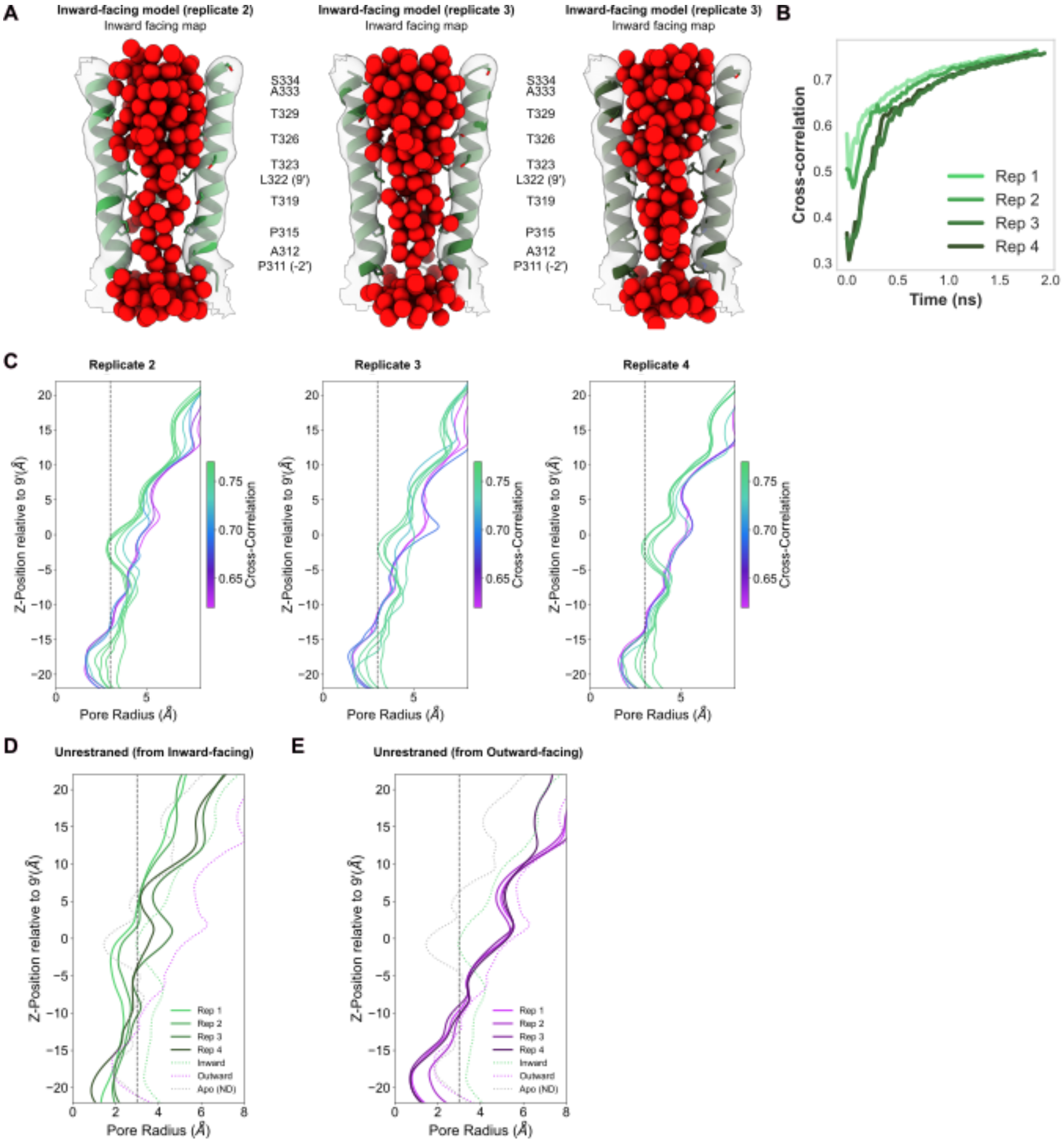


**Figure S3: Pore properties of liposome structures of ρ1EM in molecular dynamics simulations**

A) Side view of the final snapshot of three additional replicates of density fitting simulations. Models are overlaid with the inward-facing density map shown in a transparent surface and pore-lining residues shown in sticks. Red spheres represent the positions of waters. B) Cross-correlation to map of the inward-facing structure as a function of density-fitting simulation time for four replicates. C) CHAP pore profiles during three additional replicates of density colored by the cross-correlation to the density map. The dashed line represents a radius of 3 Å that is expected for the open state based on ion selectivity measurements. D) & E) CHAP pore profiles averaged over the final 50 ns of 500 ns unrestrained MD simulations of four replicates launched from the inward facing (D) and outward-facing (E) models. Dashed lines indicate profiles of the initial inward-facing model (green), outward-facing model (magenta) and apo state in nanodisc (gray) for reference.

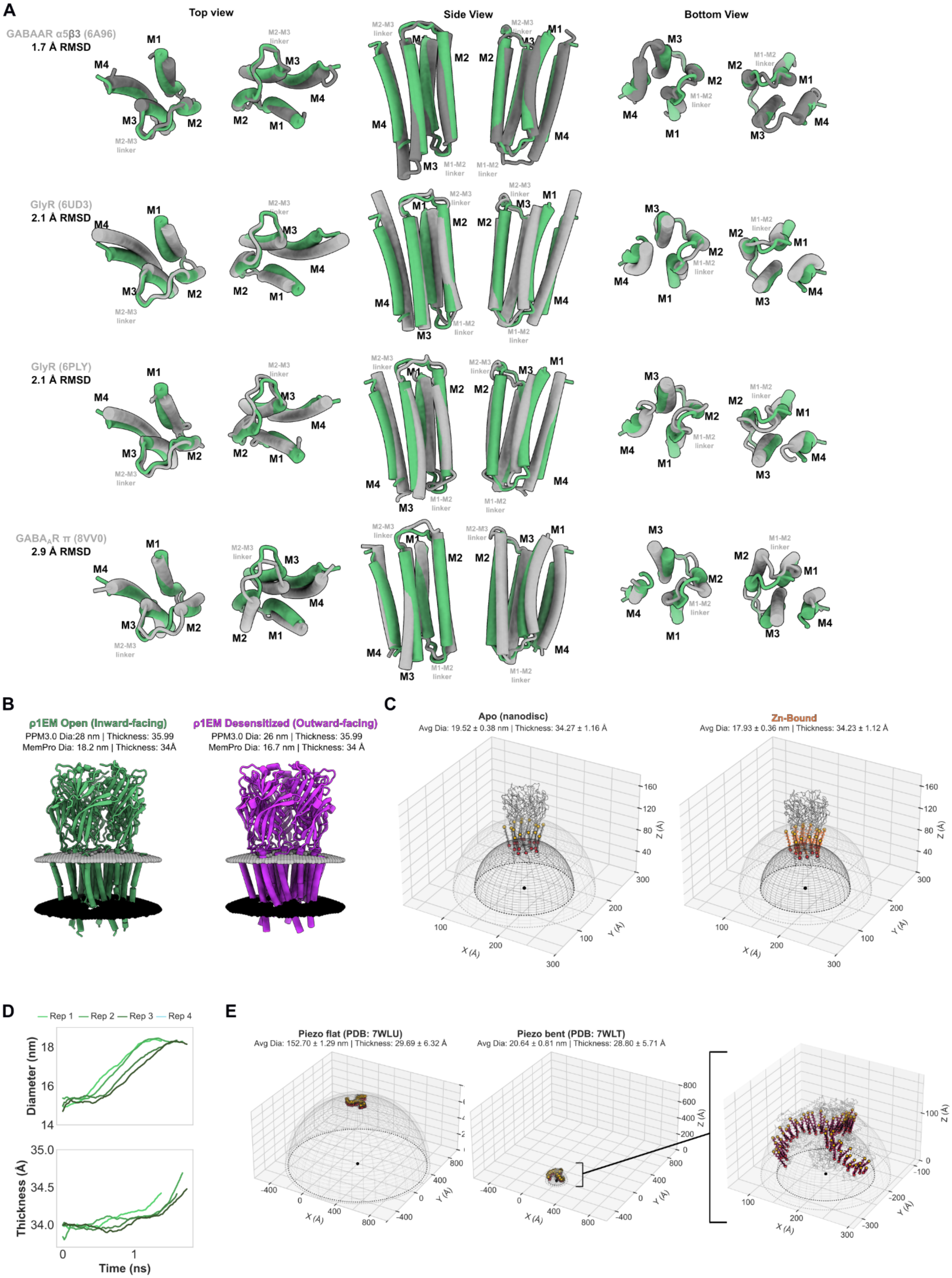

A
Top view
Side View
Bottom View
GABAAR α5β3 (6A96)
1.7 Å RMSD
GlyR (6UD3)
2.1 Å RMSD
GlyR (6PLY)
2.1 Å RMSD
$GABA_AR$ π (8VV0)
2.9 Å RMSD
M1
M2
M3
M4
M2-M3 linker
M1-M2 linker
B
ρ1EM Open (Inward-facing)
PPM3.0 Dia:28 nm | Thickness: 35.99
MemPro Dia: 18.2 nm | Thickness: 34Å
ρ1EM Desensitized (Outward-facing)
PPM3.0 Dia: 26 nm | Thickness: 35.99
MemPro Dia: 16.7 nm | Thickness: 34 Å
C
Apo (nanodisc)
Avg Dia: 19.52 ± 0.38 nm | Thickness: 34.27 ± 1.16 Å
X (Å) 100 200 300
Y (Å) 100 200 300
Z (Å) 40 80 120 160
Zn-Bound
Avg Dia: 17.93 ± 0.36 nm | Thickness: 34.23 ± 1.12 Å
X (Å) 100 200 300
Y (Å) 100 200 300
Z (Å) 40 80 120 160
D
Rep 1
Rep 2
Rep 3
Rep 4
Diameter (nm)
18
16
14
Thickness (Å)
35.0
34.5
34.0
0 1
Time (ns)
E
Piezo flat (PDB: 7WLU)
Avg Dia: 152.70 ± 1.29 nm | Thickness: 29.69 ± 6.32 Å
X (Å) -400 0 400 800
Y (Å) -400 0 400 800
Piezo bent (PDB: 7WLT)
Avg Dia: 20.64 ± 0.81 nm | Thickness: 28.80 ± 5.71 Å
X (Å) -400 0 400 800
Y (Å) -400 0 400 800
Z (Å) 0 200 400 600 800
X (Å) 100 200 300
Y (Å) -300 -200 -100
Z (Å) 0 100

**Figure S4: Properties of the transmembrane region of the open ρ1EM model**

A) Top (left), side (middle), and bottom (right) views of ρ1EM open structure (green) overlaid with other open states of $GABA_A$ and Glycine receptor structures aligned by their TMDs. Only two subunits are shown and RMSD of alignment is provided below model labels. B) Idealized sphere analysis of open (left) and desensitized (right) structures from PPM3.0 and MemPro. Cartoons are shown with the bilayer positions predicted from PPM3.0 with the outer membrane shown as yellow spheres and inner membrane shown as red spheres. Values from fits are provided below the labels. C) Fitting to idealized spheres by membrane-facing helices for the apo structure from nanodiscs (left) and $Zn^{2+}$-bound structure in liposomes (right). A trace of the protein backbone is added in gray for reference. Helical regions included in the fit are highlighted in gray and light pink for the apo and Zn-bound states, respectively. The upper hemispheres of the inner (red) and outer (yellow) spheres are shown as mesh surfaces. D) Idealized sphere diameter (top) and thickness (bottom) from four replicates of density fitting simulations starting from the model of the desensitized state and fitting the open map. E) Fitting to idealized spheres by the flattened (activated) and bent (resting) structures of Piezo from liposomes. Note that the orientation of the fit is inverted with the flattened structure best fitting to an inside-out orientation, while the bent conformation fits best as an inside-in orientation.

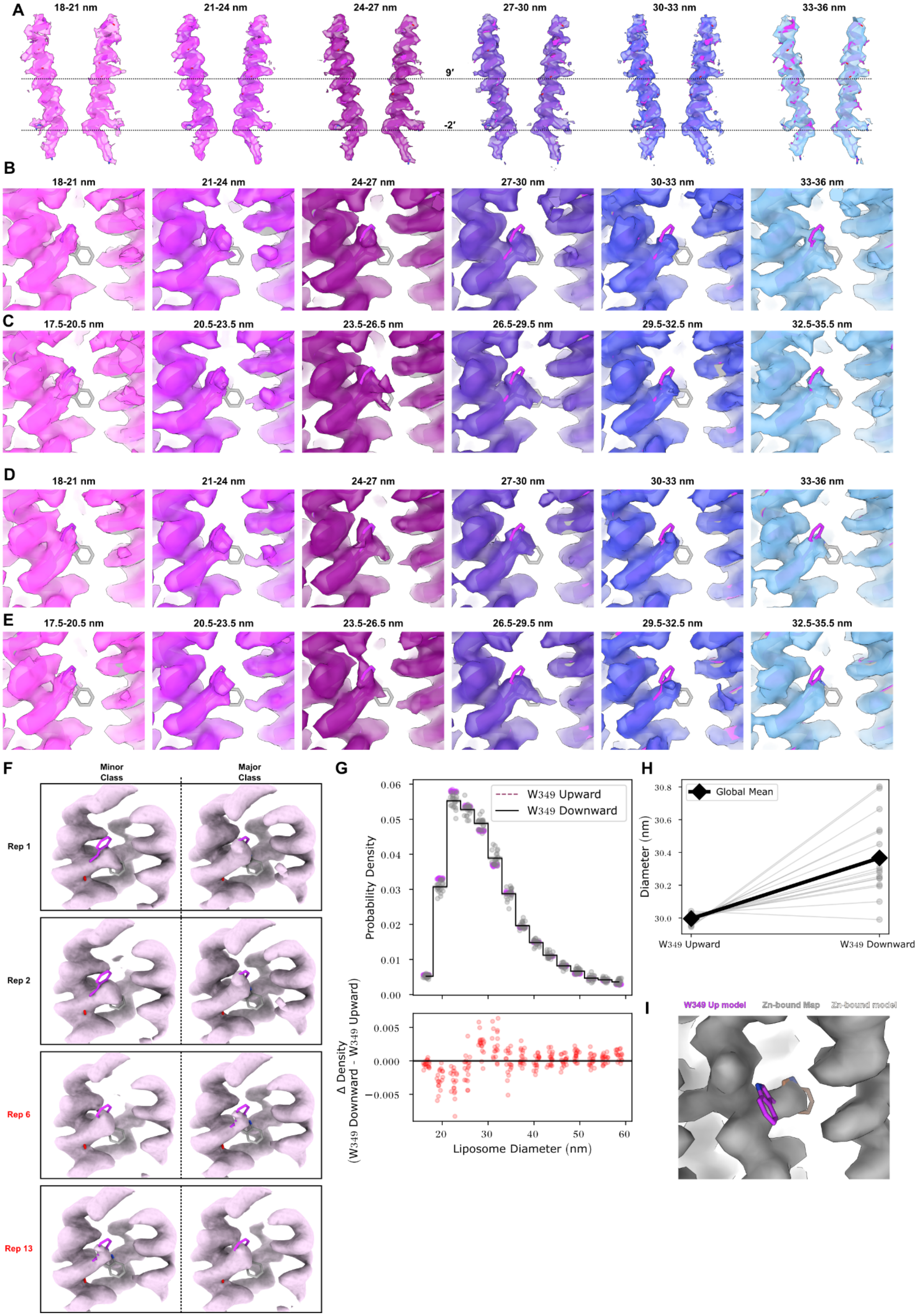

A
18-21 nm
21-24 nm
24-27 nm
27-30 nm
30-33 nm
33-36 nm
9′
-2′
B
18-21 nm
21-24 nm
24-27 nm
27-30 nm
30-33 nm
33-36 nm
C
17.5-20.5 nm
20.5-23.5 nm
23.5-26.5 nm
26.5-29.5 nm
29.5-32.5 nm
32.5-35.5 nm
D
18-21 nm
21-24 nm
24-27 nm
27-30 nm
30-33 nm
33-36 nm
E
17.5-20.5 nm
20.5-23.5 nm
23.5-26.5 nm
26.5-29.5 nm
29.5-32.5 nm
32.5-35.5 nm
F
Minor Class
Major Class
Rep 1
Rep 2
Rep 6
Rep 13
G
Probability Density
0.06
0.05
0.04
0.03
0.02
0.01
0.00
W349 Upward
W349 Downward
Δ Density (W349 Downward - W349 Upward)
0.005
0.000
−0.005
20
30
40
50
60
Liposome Diameter (nm)
H
Diameter (nm)
30.8
30.6
30.4
30.2
30.0
Global Mean
W349 Upward
W349 Downward
I
W349 Up model
Zn-bound Map
Zn-bound model

**Figure S5: Geometry-dependent properties of the transmembrane region ρ1EM in liposomes**
A) M2 helices of the consensus model of the outward-facing, W349 upward model overlaid with density map shown as transparent colored surface for maps from ρ1EM in liposomes of differing size. B) Zoomed view of the W349 density for ρ1EM in liposomes of different sizes. The W349 upward (magenta) and downward (gray) models are shown as sticks for reference. C) Same zoomed view as panel B for electron density maps from ρ1EM in liposomes with bin windows shifted by 0.5 nm relative to panel B. D & E) Same analysis as panels B & C for ρ1EM in liposomes sorted using a UNet model instead of a UNet++ model for membrane segmentation. F) Example densities from four out of twenty replicates of 3D classification on W349 density showing two replicates that were included in the analysis (left), and the two that were excluded (right) due to poor separation of the W349 downward state. G) Top: Histogram of liposome size distribution following 18 replicates of 3D classification on the density of W349. Points show results from individual replicates while lines show averages for the W349 upward (magenta) and downward (gray) classes. Bottom: Difference in distribution as a function of liposome size for the distributions plotted above. Points show differences from individual pairs within replicates while the line shows the average and the red shaded region represents +/- 1 standard deviation. H) Mean liposome sizes for particles in the W349 upward (left) and downward (right) classes. Gray points show means from individual replicates, with pairs from the same round of classification connected by lines. Black diamonds and lines show the averages across the 18 replicates. I) Comparison of the W349 density in the $Zn^{2+}$-bound state (gray surface) with the upward (magenta) and downward (light pink) orientations of W349.

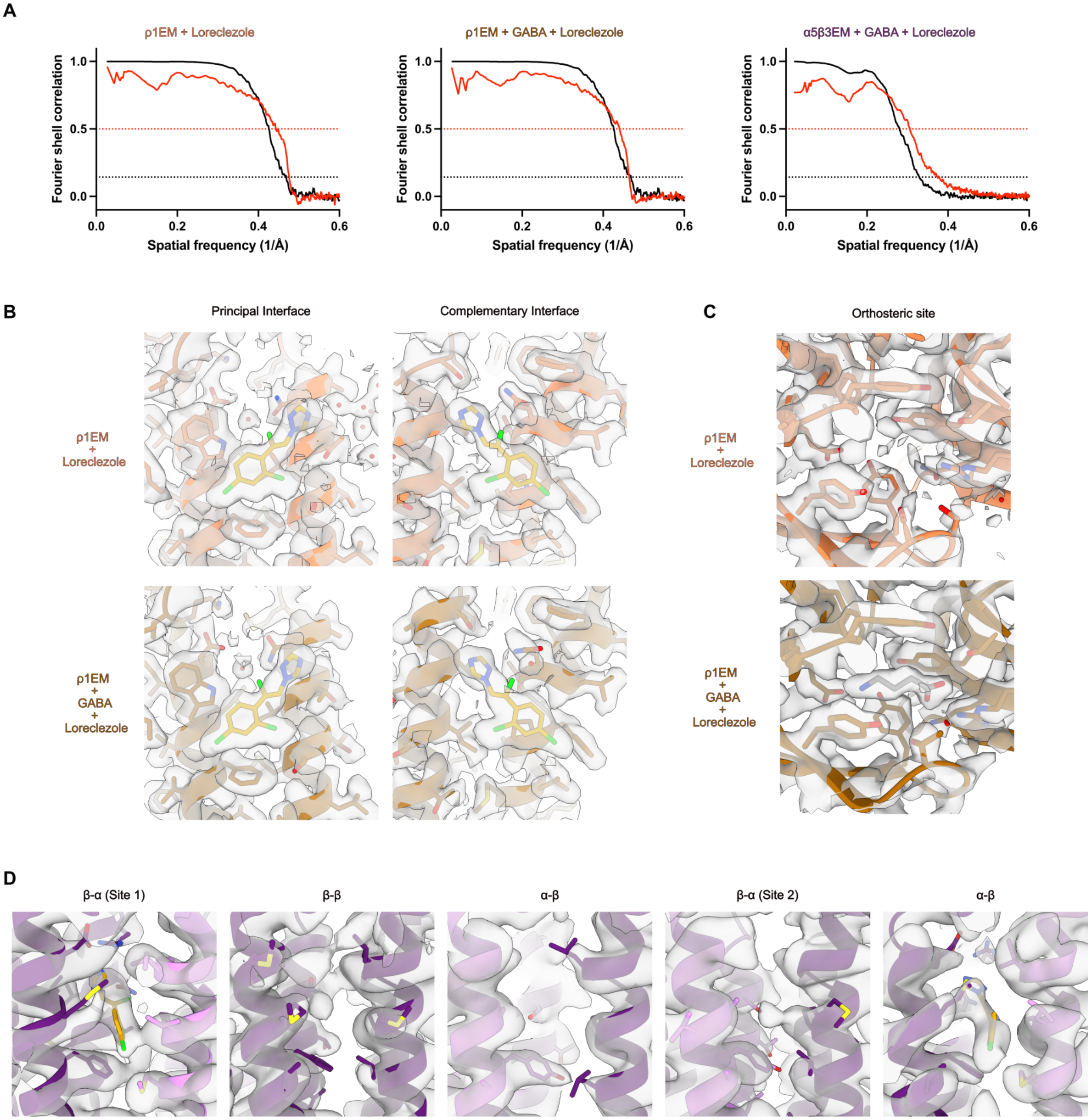


**Figure S6: Structure determination of ρ1EM and α5β3EM with loreclezole**
A) Half-map (black) and model-to-map FSC curves (red) for structures of ρ1EM and α5β3EM bound to loreclezole. B) Density (transparent surface) overlaid with atomic models for ρ1EM bound to loreclezole in the absence (top row) or presence (bottom row) of GABA shown facing the principal subunit (left column) or complementary subunit (right column). C) Densities (transparent surface) overlaid with atomic models at the orthosteric site for ρ1EM bound to loreclezole in the absence (top) or presence (bottom) of GABA. D) Densities at the 5 subunit interfaces in the TMD of α5β3EM.

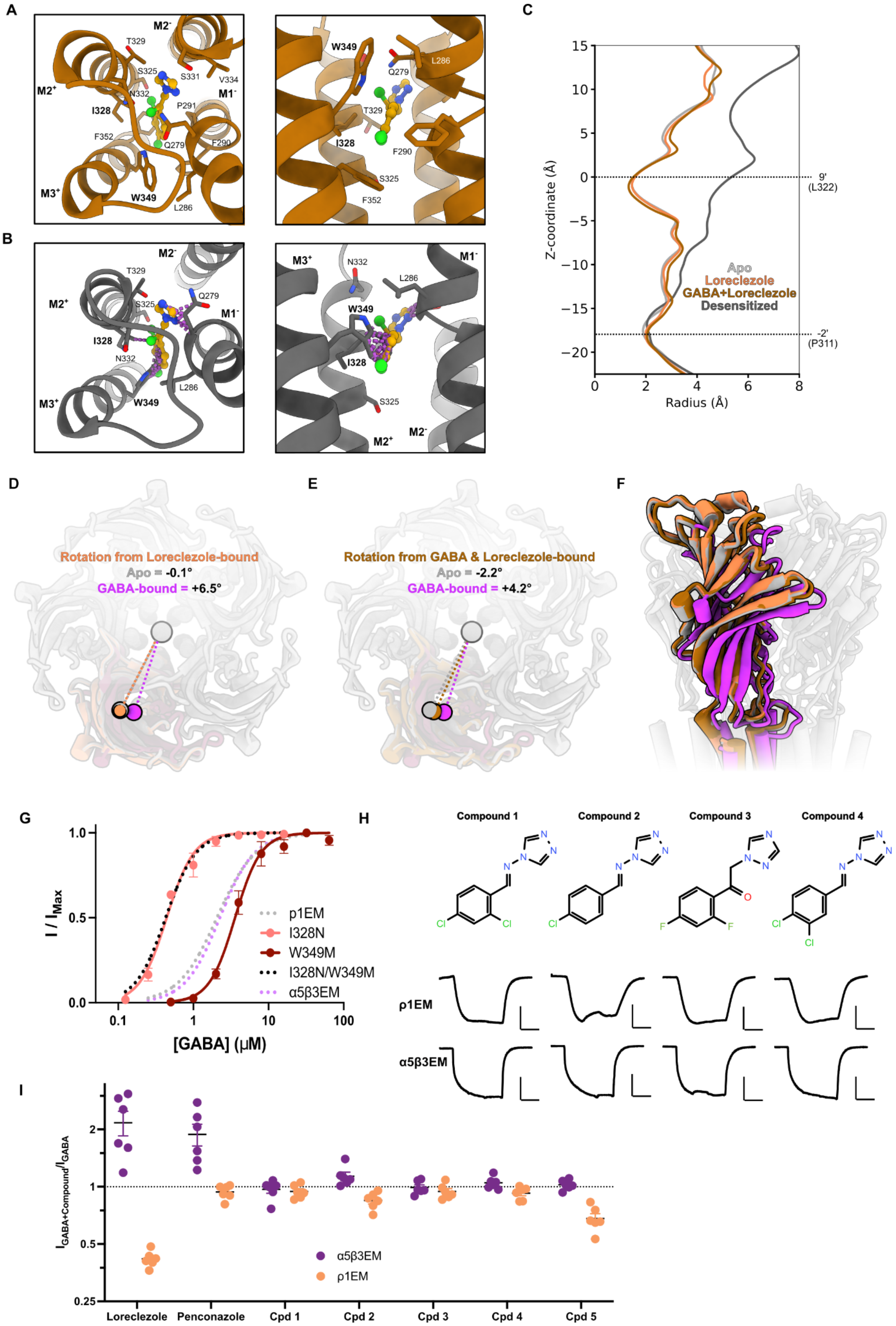

A
M2⁻
T329
S325
S331
V334
M2⁺
N332
M1⁻
P291
I328
F352
Q279
F290
M3⁺
W349
L286
W349
L286
Q279
T329
I328
F290
S325
F352
B
M2⁻
T329
Q279
M2⁺
S325
M1⁻
I328
N332
L286
M3⁺
W349
M3⁺
N332
M1⁻
L286
W349
I328
S325
M2⁻
M2⁺
C
Z-coordinate (Å)
15
10
5
0
−5
−10
−15
−20
0 2 4 6 8
Radius (Å)
9' (L322)
-2' (P311)
Apo
Loreclezole
GABA+Loreclezole
Desensitized
D
Rotation from Loreclezole-bound
Apo = -0.1°
GABA-bound = +6.5°
E
Rotation from GABA & Loreclezole-bound
Apo = -2.2°
GABA-bound = +4.2°
F
G
I / $I_{Max}$
1.0
0.5
0.0
0.1 1 10 100
[GABA] (µM)
p1EM
I328N
W349M
I328N/W349M
α5β3EM
H
Compound 1
Compound 2
Compound 3
Compound 4
N
Cl
F
O
ρ1EM
α5β3EM
I
$I_{GABA+Compound}/I_{GABA}$
2
1
0.5
0.25
α5β3EM
ρ1EM
Loreclezole
Penconazole
Cpd 1
Cpd 2
Cpd 3
Cpd 4
Cpd 5

**Figure S7: Mechanism of ρ1EM inhibition by loreclezole and subtype selectivity of analogs**

A) Loreclezole binding pocket in the structure of ρ1EM bound to GABA in the presence of loreclezole shown from a top (left) and side (right) view. B) Structure of the loreclezole binding site in the desensitized (PDB ID 8RH8) structure shown from the top (left) and side (right). Loreclezole position is shown based on a superposition of the displayed helices of the GABA+loreclezole-bound structure in A) with clashes highlighted by purple dashes. C) CHAP pore profiles of ρ1EM bound to loreclezole in the absence (light orange) and presence (dark orange) of GABA with the apo (light gray) and desensitized (dark gray) profiles in nanodisc added for reference. D) Rotation of the ECD in the loreclezole-bound structure (light orange) relative to the apo (gray) or desensitized structure (pink). Spheres mark the centers of mass for single ECD subunits and dashed lines are added to connect the centers of mass to the individual subunits to the center of mass for the full ECD to highlight the rotation movement. Protein models are overlaid as transparent cartoons for reference. E) Rotation of the ECD in the GABA+loreclezole-bound structure (dark orange) relative to the apo (gray) or desensitized structure (pink). Spheres mark the centers of mass for single ECD subunits and dashed lines are added to connect the centers of mass to the individual subunits to the center of mass for the full ECD to highlight the rotation movement. Protein models are overlaid as transparent cartoons for reference. F) Overlay of models for Apo (light gray) and desensitized (pink) ρ1EM in nanodiscs with loreclezole-bound structures in the absence (light orange) or presence (dark orange) of GABA. Orientations are aligned by their TMDs and four subunits are rendered transparent for clarity.

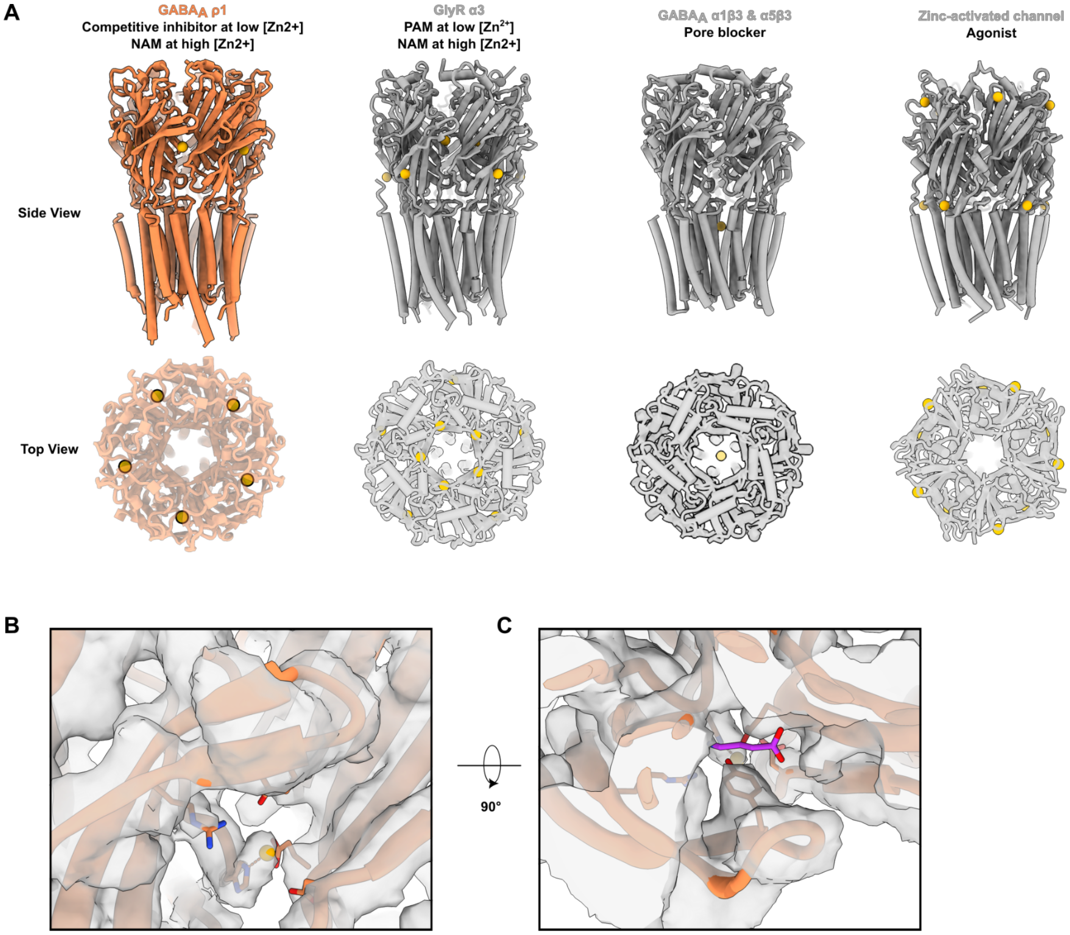


**Figure S8: Comparison of $Zn^{2+}$-bound ρ1EM model and map to other to other models**
A) Structures of eukaryotic members of the pentameric ligand-gated channel family highlighting the position of Zn binding sites with yellow spheres shown from the side (upper) and top (lower). The functional effect of Zn on channel activity is listed under the model labels. B) Overlay of the density map (transparent surface) with the model for Zn-bound ρ1EM. Zinc is shown as a yellow sphere while residues within 4.5 Å are shown as sticks. B) Top view of the overlay of the density map and model depicted as in panel A. GABA coordinates from the outward-facing model are shown for reference of the GABA-binding site where no density is observed in the Zn-bound dataset.
